# Antimicrobial and antivirulence activities of selected bioactive phytochemicals against *Clostridioides difficile*

**DOI:** 10.64898/2026.12.11.773170

**Authors:** Eduardo Fernández-Madrid, Javier Casado, Pilar Irún, Karel Mena-Ulecia, Elena Alvarado, Jessica Bueno, Sonia Algarate, Ángel Lanas, Andrés González

**Affiliations:** Group of Translational Research in Digestive Disease, Institute for Health Research Aragón (IIS Aragón). San Juan Bosco 13, 50009 Zaragoza, Spain; Department of Biochemistry and Molecular & Cellular Biology, University of Zaragoza. Pedro Cerbuna 12, 50009 Zaragoza, Spain; Biomedical Research Networking Centre in Hepatic and Digestive Diseases (CIBERehd). Monforte de Lemos 3-5, 28029 Madrid, Spain; Department of Biological and Chemical Sciences, Catholic University of Temuco. Rudecindo Ortega 2950, Temuco, Chile; Research Center for Bioproducts and Advanced Materials (BioMA), Catholic University of Temuco. Rudecindo Ortega 2950, Temuco, Chile; Microbiology Service, University Clinic Hospital Lozano Blesa. San Juan Bosco 15, 50009 Zaragoza, Spain; Biomedical Research Networking Centre in Infectious Diseases (CIBERinfec). Monforte de Lemos 3-5, 28029 Madrid, Spain; Department of Medicine, Psychiatry and Dermatology, University of Zaragoza. Pedro Cerbuna 12, 50009 Zaragoza, Spain; Digestive Diseases Service, University Clinic Hospital Lozano Blesa. San Juan Bosco 15, 50009 Zaragoza, Spain; Institute for Biocomputation and Physics of Complex Systems (BIFI). Mariano Esquilor (Edif. I+D), 50018 Zaragoza, Spain

**Keywords:** *Clostridioides difficile*, antimicrobial, antivirulence, phytochemicals, medicinal plants, natural products, plant-derived compounds, RNA polymerase

## Abstract

*Clostridioides difficile* is the most common cause of healthcare-associated diarrhoea worldwide. Infection can progress to severe complications like toxic megacolon and fulminant colitis which can lead to fatal outcomes. The emergence of hypervirulent, epidemic and antibiotic-resistant strains in the last two decades have increased the frequency and severity of *C. difficile* infections, leading to an urgent need of novel antimicrobial therapies. In the present study, we evaluated the antimicrobial activity of 22 phytochemicals of different chemical classes against *C. difficile* through determination of both minimum inhibitory and minimal bactericidal concentrations (MIC, MBC). Those phytochemicals that demonstrated stronger antibacterial actions were further evaluated in their potential as inhibitors of *C. difficile* toxin production. At least four phytochemicals, including sophoraflavanone G, sanguinarine, α-mangostin, and gossypol, exhibited potent antimicrobial activities against *C. difficile*, with MIC values in the range of 0.5 to 16 mg/L. In addition, these plant-derived bioactive compounds exhibited additive effect in combination with first-line antibiotic vancomycin and significantly reduced TcdA and TcdB production of *C. difficile* 630 at sublethal concentrations. Molecular docking analyses predicted putative binding sites of several phytochemicals in the *C. difficile* RNA polymerase, which could suggest that this essential enzyme can function as target for phytochemicals with previously recognized antibacterial properties. The results presented here further support the use of medicinal plants and plant-derived bioactive compounds as effective antimicrobials. Given the strong antibacterial and/or antivirulence properties exhibited by certain phytochemicals against *C. difficile* in the present study, but considering their previous recognized toxicity, these molecules could constitute valuable scaffolds for the generation of novel antimicrobials that retain the therapeutic benefits with less toxicity.

## 1. Introduction

*Clostridioides difficile (*formerly *Clostridium difficile)* is an obligate anaerobic Gram-positive toxin-producing opportunistic pathogen, considered the leading cause of hospital-associated diarrhoea and an increasing threat to global health [1–3]. *C. difficile* infection (CDI) can manifest in a wide range of clinical conditions, from asymptomatic carrier or self-limiting diarrhoea and mild colitis to more severe conditions such as toxic megacolon and fulminant colitis that can reach a mortality of up to 80% [4]. Almost a quarter of a million people acquire CDI each year in the United States causing near to 14,000 deaths [2]. In Europe, healthcare-associated CDI is estimated in more than 152,000 cases with 3700 deaths each year. In Spain, the prevalence of CDI has been doubled in less than a decade [5].

CDI is transmitted by the faecal-oral route. As other members of phylum Firmicutes, *C. difficile* possess the ability to produce highly resistant endospores, which constitute the key transmission vehicle [6,7]. Despite vegetative cells are excreted in the stools of infected humans and animals, they are unable to persist for a long time in oxygenated environments, and if ingested, are mostly eliminated by gastric acid and digestive enzymes [1,8]. Germination of ingested spores in the small intestine requires a favourable environment, which provides several germinant and co-germinant signals, as well as low concentration of germination inhibitors [9]. Once germination takes place, subsequent colonization of colon epithelium by metabolically active *C. difficile* cells triggers the expression of several virulence factors, including toxin A (TcdA) and toxin B (TcdB), and in some strains the binary toxin CDT [8,10]. TcdA and TcdB are considered the major virulence factors in CDI pathogenesis. Both exotoxins are glycosyltransferases encoded within a 19.6-kb pathogenicity locus (PaLoc), which is present in the genomes of toxigenic strains and absent from non-toxigenic isolates [11]. The PaLoc region contains four additional genes encoding the proteins TcdR, TcdE, TcdL and TcdC, which are thought to play a role in the regulation of toxin expression and secretion [12]. The *tcdA* and *tcdB* genes are transcriptionally activated by TcdR, a member of the σ70 family of RNA polymerase σ-factors. When expressed and secreted within the colon, TcdA and TcdB bind host cell receptors, are endocytosed by host cells and inactivate Rho-family GTPases via glycosylation. Inactivation of Rho GTPases disrupts the host cytoskeleton and accelerates the breakdown of epithelium barrier function, causing cause inflammation, extensive fluid secretion, and tissue necrosis [13,14].

A healthy gut microbiome supports a hostile environment for germination of *C. difficile* spores and proliferation of vegetative cells in the human intestine. Gut normal microbiota competes for essential nutrients like carbohydrates or glycine (a spore co-germinant), metabolizes primary bile acids like taurocholate (major germinant) into secondary bile acids that prevent vegetative growth, but also produces short-chain fatty acids such as acetate, butyrate, propionate, and valerate, which have a direct inhibitory effect on *C. difficile* growth [9,10,15–17]. Disruption of gut microbiota due to the administration of broad-spectrum antibiotics leads to the loss of the microbiome-mediated colonization resistance and constitutes the main risk factor for CDI [18,19]. In fact, some antibiotics commonly used to treat CDI such as metronidazole and vancomycin can exacerbate dysbiosis and increase sensitivity of patients to recurrences [20–22]. Narrow-spectrum antimicrobials like fidaxomicin selectively target *C. difficile* while having minimal effects on normal microbiota thereby promoting the restoration of colonization resistance, diminishing recurrence episodes and increasing clinical success rates [23,24]. The limited arsenal of recommended antibiotics against CDI in current clinical guidelines [25,26], their association in a greater or lesser degree with CDI recurrences, the increasing levels of antimicrobial resistance by *C. difficile* isolates worldwide [27–29], as well as the emergence and spread of hypervirulent and epidemic strains [30,31] give rise to the urgent need of new therapeutic strategies.

For millennia, plant-derived natural products have been used by humans as remedies to cure common ailments, disinfect wounds and treat infectious diseases [32], including gastrointestinal disorders [33]. At present, medicinal plants, their extracts or purified phytochemicals are frequently used to treat or alleviate the symptoms of diarrhoea [34,35], gastroenteritis [36], gastritis [37], peptic ulcer disease [38], and functional gastrointestinal disorders [39,40], but also as alternatives or adjuvants of antibiotics to combat clinically relevant gastrointestinal pathogens [41,42]. Traditional medicine has also been considered to treat CDI, and several *in vitro* and *in vivo* analyses have been carried out in order to evaluate the anti-clostridial effects of raw natural products [43,44], plant extracts [44,45], and purified phytochemicals [46–49]. In this regard, garlic juice and garlic tablets demonstrated appreciable antimicrobial activity against *C. difficile* [43], while mice fed with apple polyphenol extract exhibited higher survival rates and improved diarrhoea symptoms in a *C. difficile* infection model [45]. Purified naturally occurring phytochemicals evaluated so far against *C. difficile* exhibited MIC values ≥ 16 mg/L [46,48,49]. Tannic acid was found to inhibit *C. difficile* associated diarrhoea in infected mice, improved survival rates, and alleviated disease severity [49].

In the present study, we investigated the antimicrobial and antivirulence activities of twenty-two bioactive phytochemicals against *C. difficile*. All the selected plant-derived molecules have previously demonstrated strong antimicrobial and/or antivirulence effects against clinically relevant pathogens, including the flavonoids chrysin, apigenin, hesperetin, naringenin, baicalein, quercetin and sophoraflavanone G [50,51], but also other natural products like piperine, resveratrol, curcumin, emodin [51,52], berberine, allicin, carvacrol, osthole, eugenol, matrine [51,53], α-mangostin [54], sanguinarine [55], thymoquinone [56], harmol [57], and gossypol [58]. The effects of these phytochemicals on the *in vitro* viability of different *C. difficile* strains were evaluated. Those phytochemicals that demonstrated stronger antibacterial actions were further analysed in their potential as inhibitors of *C. difficile* toxin production.

## 2. Results

### 2.1. Several phytochemicals exhibited potent bactericidal activities against *C. difficile*

Twenty-two natural plant-derived bioactive compounds belonging to a variety of chemical classes encompassing flavonoids, non-flavonoid polyphenols, alkaloids, quinones, among others (Figure 1, Supplementary Table S1) were selected based on previous scientific evidences of their antimicrobial actions.

**Figure 1.**
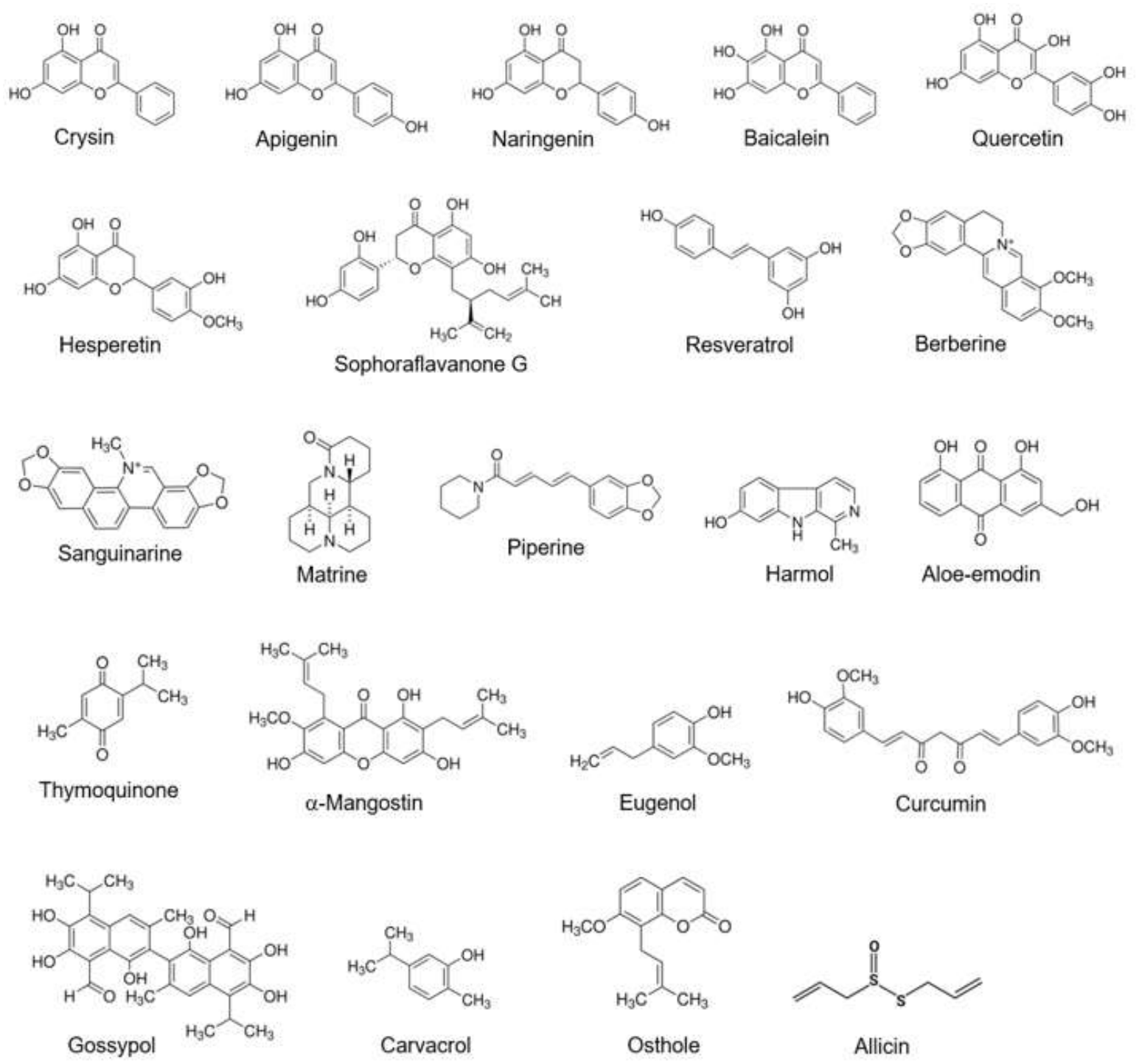
Chemical structures of the natural bioactive phytochemicals evaluated in this study.

The antibacterial activities of these compounds on *C. difficile* were evaluated by determining both minimal inhibitory concentration (MIC) and minimal bactericidal concentration (MBC) against three different strains of this pathogen, including the local hypervirulent strain 897605 (PCR-ribotype 078) isolated from stool samples of a symptomatic patient, the multidrug-resistant strain 630 (PCR-ribotype 012) and the epidemic hypervirulent strain R20291 (PCR-ribotype 027). As shown in Table 1, most of the natural phytochemicals evaluated in this study exhibited moderate to slight antimicrobial activities against *C. difficile*, with MBC values ≥ 32 mg/L. However, at least four compounds markedly suppressed the viability (MBC ≤ 16 mg/L) of *C. difficile*, while two of these plant-derived natural products, i.e., sophoraflavanone G and α-mangostin, exhibited levels of *C. difficile* growth inhibition in the range of first-line antibiotics, with MIC values in the range of 0.5 to 2 mg/L.

**Table 1.** Minimal inhibitory and bactericidal concentrations of a variety of phytochemicals against *C. difficile*.

| **Phytochemical or drug** | **Type of compound** | **MIC (MBC), mg/L** |  |  |
|  |  | ***C. difficile* 897605** | ***C. difficile* 630 (DSM 27543)** | ***C. difficile* R20291 (DSM 27147)** |
|---|---|---|---|---|
| Chrysin | flavonoid | >64 (>64) | >64 (>64) | >64 (>64) |
| Apigenin | flavonoid | 64 (>64) | >64 (>64) | >64 (>64) |
| Naringenin | flavonoid | 64 (>64) | 64 (>64) | 64 (>64) |
| Baicalein | flavonoid | 16 (16) | 16 (16) | 32 (32) |
| Quercetin | flavonoid | 16 (16) | 16 (16) | 32 (32) |
| Hesperetin | flavonoid | 64 (>64) | >64 (>64) | >64 (>64) |
| Sophoraflavanone G | flavonoid | 1 (2) | 2 (2) | 2 (2) |
| Resveratrol | stilbenoid | 64 (>64) | >64 (>64) | >64 (>64) |
| Berberine | alkaloid | >64 (>64) | >64 (>64) | >64 (>64) |
| Sanguinarine | alkaloid | 2 (4) | 8 (8) | 8 (8) |
| Matrine | alkaloid | >64 (>64) | >64 (>64) | >64 (>64) |
| Piperine | alkaloid | >64 (>64) | >64 (>64) | >64 (>64) |
| Harmol | alkaloid | >64 (>64) | 64 (64) | >64 (>64) |
| Aloe-emodin | anthraquinone | 32 (32) | 16 (32) | 32 (32) |
| Thymoquinone | benzoquinone | >64 (>64) | >64 (>64) | >64 (>64) |
| α-Mangostin | xanthone | 0.5 (1) | 2 (2) | 1 (1) |
| Eugenol | allylbenzene | >64 (>64) | >64 (>64) | >64 (>64) |
| Curcumin | curcuminoid | 64 (>64) | 32 (64) | 32 (64) |
| Gossypol | polyphenolic aldehyde | 8 (8) | 8 (8) | 16 (16) |
| Carvacrol | monoterpenoid phenol | >64 (>64) | >64 (>64) | >64 (>64) |
| Osthole | coumarin | 32 (32) | 32 (32) | 32 (32) |
| Allicin | thiosulfinate | 64 (>64) | 64 (>64) | 64 (>64) |
| MTZ | antibiotic | 0.5 (0.5) | 0.5 (0.5) | 0.25 (0.5) |
| FDX | antibiotic | ≤0.12 (≤0.12) | ≤0.12 (≤0.12) | ≤0.12 (≤0.12) |
| VAN | antibiotic | 1 (1) | 2 (2) | 1 (1) |
| TET | antibiotic | 8 (8) | 16 (16) | ≤0.12 |
| ERY | antibiotic | 0.25 (0.25) | >64 (>64) | >64 (>64) |

MIC, minimal inhibitory concentrations; MBC, minimal bactericidal concentrations; MTZ, metronidazole; FDX, fidaxomicin; VAN, vancomycin; TET, tetracycline; ERY, erythromycin.

In most cases, the lowest concentration of each phytochemical that completely inhibited the visible growth of *C. difficile* after 48 h of exposure was also the same that prevented the growth of ≥99.9% of bacterial cells after subculture on the antimicrobial-free medium. No appreciable differences were observed in the antimicrobial activity of each compound with respect to the antibiotic-resistance profile or PCR-ribotype of the *C. difficile* strains used in this study.

### 2.2. Some of highly bactericidal phytochemicals exhibited additive effects with vancomycin against *C. difficile*

Besides their recognized functions as antimicrobial molecules, phytochemicals could act as enhancers or adjuvants of first-line antibiotics in combinatory therapies. Hence, the *in vitro* combinatory effects in the antimicrobial action of most potent anti-*C. difficile* bactericidal phytochemicals (MBC ≤ 16 mg/L) in conjunction with the broad-spectrum antibiotic vancomycin were assessed by checkerboard assays. As described in Table 2, the FICI value calculated after the exposure of *C. difficile* 630 to the antibiotic vancomycin in combination with either baicalein, quercetin, sophoraflavanone G, sanguinarine, α-mangostin or gossypol, resulted in all cases in the range between >0.5 and ≤1, which indicates an additive effect in the action of both antimicrobials. Thus, the combined antibacterial activity of vancomycin with any of these bactericidal phytochemicals appeared slightly higher *in vitro* than the antibacterial activity of each compound individually.

**Table 2.** Interaction of selected bactericidal phytochemicals with vancomycin against *C. difficile* 630.

| **Phytochemical** | **FIC<sub>VAN</sub>** | **FIC<sub>PHYTO</sub>** | **FICI<sup>1</sup>** | **Interaction<sup>2</sup>** |
|---|---|---|---|---|
| Baicalein | 0.5 | 0.5 | 1 | Additive |
| Quercetin | 0.5 | 0.25 | 0.75 | Additive |
| Sophoraflavanone G | 0.5 | 0.5 | 1 | Additive |
| Sanguinarine | 0.5 | 0.5 | 1 | Additive |
| α-Mangostin | 0.5 | 0.5 | 1 | Additive |
| Gossypol | 0.5 | 0.5 | 1 | Additive |

<sup>1</sup> Fractional inhibitory concentration index (FICI) = FIC<sub>VAN</sub> (MIC<sub>VAN</sub> in the presence of phytochemical/MIC<sub>VAN</sub> alone) + FIC<sub>PHYTO</sub> (MIC<sub>PHYTO</sub> in the presence of VAN/MIC<sub>PHYTO</sub> alone). <sup>2</sup> According to the FICI value, the interaction between two antimicrobials against a particular bacterial strain can be classified as synergism (FICI ≤ 0.5), additive (FICI > 0.5 to ≤1), no interaction or neutral (FICI > 1 to ≤4), and antagonism (FICI > 4). VAN, vancomycin. PHYTO, phytochemical. FIC, fractional inhibitory concentration. MIC, minimal inhibitory concentration.

### 2.3. Sophoraflavanone G, α-mangostin and sanguinarine significantly reduced toxin production in ***C. difficile*.**

In addition to their noticeable effect on the pathogen cell viability, we further analysed the possible antivirulence activities of sublethal concentrations of the most potent bactericidal phytochemical (sophoraflavanone G, α-mangostin, sanguinarine and gossypol) on the expression of the primary and most critical virulence factors of *C. difficile*, its two large glycosylating exotoxins TcdA (toxin A) and TcdB (toxin B). For these evaluations, fresh BHIS cultures of the toxigenic strain *C. difficile* 630 (*tcdA*^+^, *tcdB*^+^) adjusted to 10^6^ CFU/mL were exposed to 0.5 × MIC of each phytochemical during 48 h at 37 °C under anaerobic conditions, after which the levels of toxins A and B secreted to supernatants were quantified separately by a commercial enzyme-linked immunosorbent assay (ELISA) kit.

As shown in Figure 2, the expression levels of both toxins were markedly different, with toxin B being nearly 100 times less abundant in the supernatants than toxin A. This finding was not surprising because the expression of *tcdB* is reported to be 10 to 100-fold lower than *tcdA* [59]. Each gene has its own promoter and responds differently to a variety of regulators and environmental conditions [12]. Sub-MIC levels of the bactericidal phytochemicals sophoraflavanone G, α-mangostin and sanguinarine significantly reduced toxin production *in vitro*, while gossypol had no effect on the expression of these virulence factors. Notably, a final concentration of α-mangostin or sanguinarine equivalent to the half of their MIC values on *C. difficile* 630 led to >90% inhibition of both toxin A (Figure 2a) and toxin B (Figure 2b) production in the same strain.

**Figure 2.**
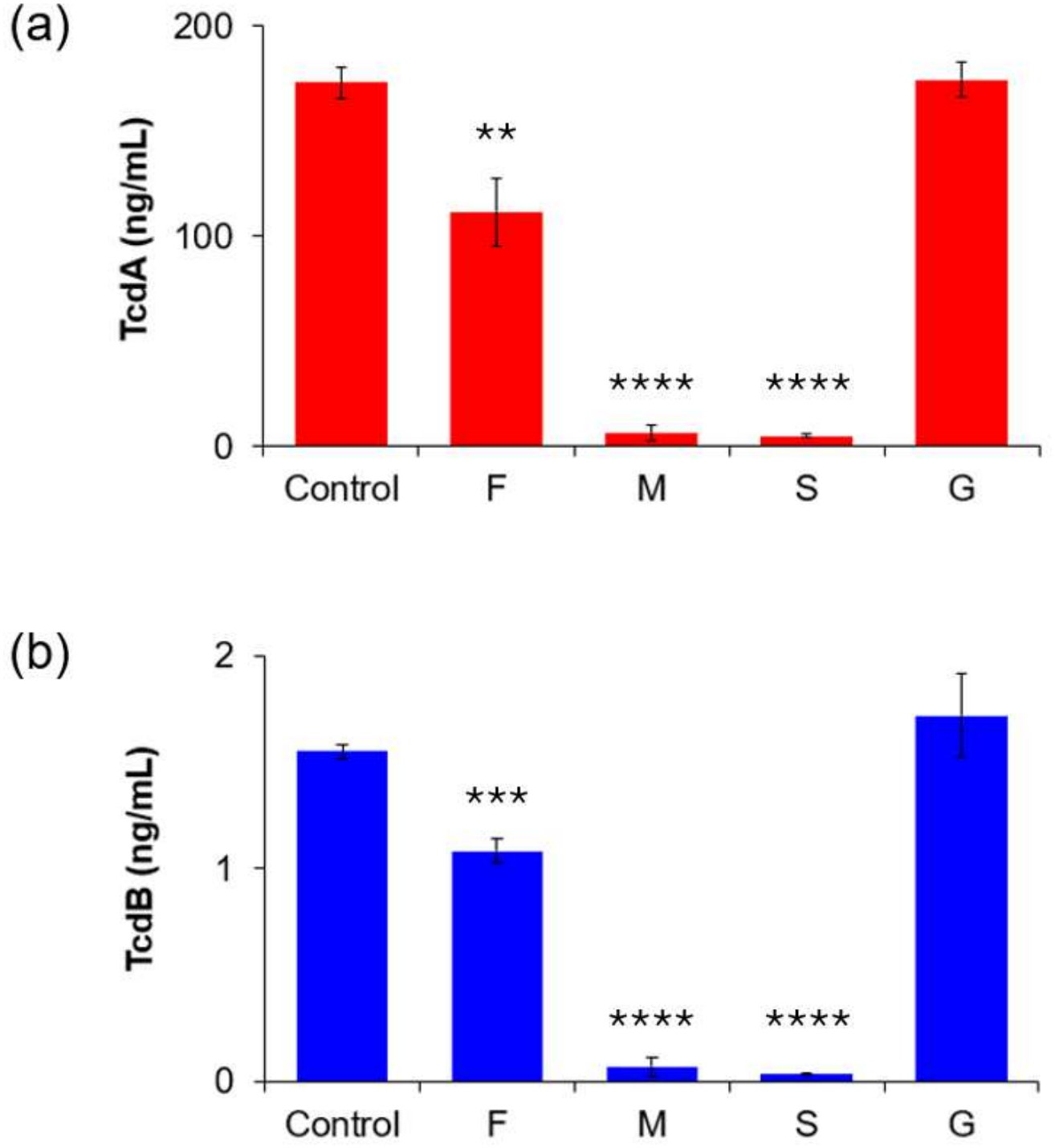
Toxin inhibition activity of selected phytochemicals against *C. difficile*. Fresh cultures of *C. difficile* 630 were exposed to 0.5 × MIC of sophoraflavanone G (F), α-mangostin (M), sanguinarine (S), or gossypol (G), and incubated for 48 h at 37 °C under anaerobic conditions. Cultures exposed to DMSO (vehicle) instead the natural products were included as controls. Quantification of *C. difficile* toxin A **(a)** and toxin B **(b)** in culture supernatants were carried out using the TGC-E002-1 ELISA kit (tgcBIOMICS GmbH). Experiments were performed twice in triplicate; vertical bars represent standard deviations. Experiments were performed twice in triplicate. ** *p* < 0.01; *** *p* < 0.001; \*\*\*\**p* < 0.0001 (unpaired Student’s *t*-test).

### 2.4. *C. difficile* RNA polymerase is a putative target of phytochemicals

In the present study, several natural phytochemicals demonstrated potent bactericidal activities with MIC values in the range of first-line antibiotics. In addition, some of these plant-derived bioactive compounds significantly decreased the expression of both TcdA and TcdB at sub-MIC concentrations. In *C. difficile*, the RNA polymerase (RNAP) is essential for cell viability, but also to express a plethora of key virulence factors, including the exotoxins A and B. Hence, the dual bactericidal and antivirulence effects of certain phytochemical on *C. difficile* observed here could be the result of disturbing the crucial function of RNAP. We investigated the occurrence of putative binding sites for selected phytochemicals in the multi-subunit structure of the *C. difficile* RNAP holoenzyme (PDB 7L7B) by molecular docking. For this *in silico* analysis, we selected 10 different phytochemicals, including those that previously showed strong bactericidal activities against *C. difficile* (MBC ≤ 16 mg/L), but also four additional plant-derived molecules which exhibited slight or inapparent antimicrobial effect *in vitro* against this pathogen in our previous experiments, i.e., piperine, naringenin, harmol and thymoquinone. In order to validate the performance and accuracy of our docking analyses, the *C. difficile* RNAP native ligand fidaxomicin (FDX) was re-docked using the same methodology applied to the other ligands, and the root-mean-square deviation (RMSD) between the predicted ligand pose and the native crystal pose was calculated. The re-docking of FDX in the *C. difficile* RNAP holoenzyme indicated a satisfactory accuracy of our docking determinations, since the native ligand adopted an orientation that reproduced its experimentally resolved structure with a RMSD value of 0.85 Å [60] (Supplementary Figure S1).

As depicted in Figure 3a, b, Table 3, and Supplementary Figures S2, S3, all the phytochemicals evaluated in the docking analyses, even those showing scarcely bactericidal effects against *C. difficile*, bound to the RNAP holoenzyme structure occupying at least four different putative binding sites, comprising the RNAP subunits β and β’.

**Figure 3.**
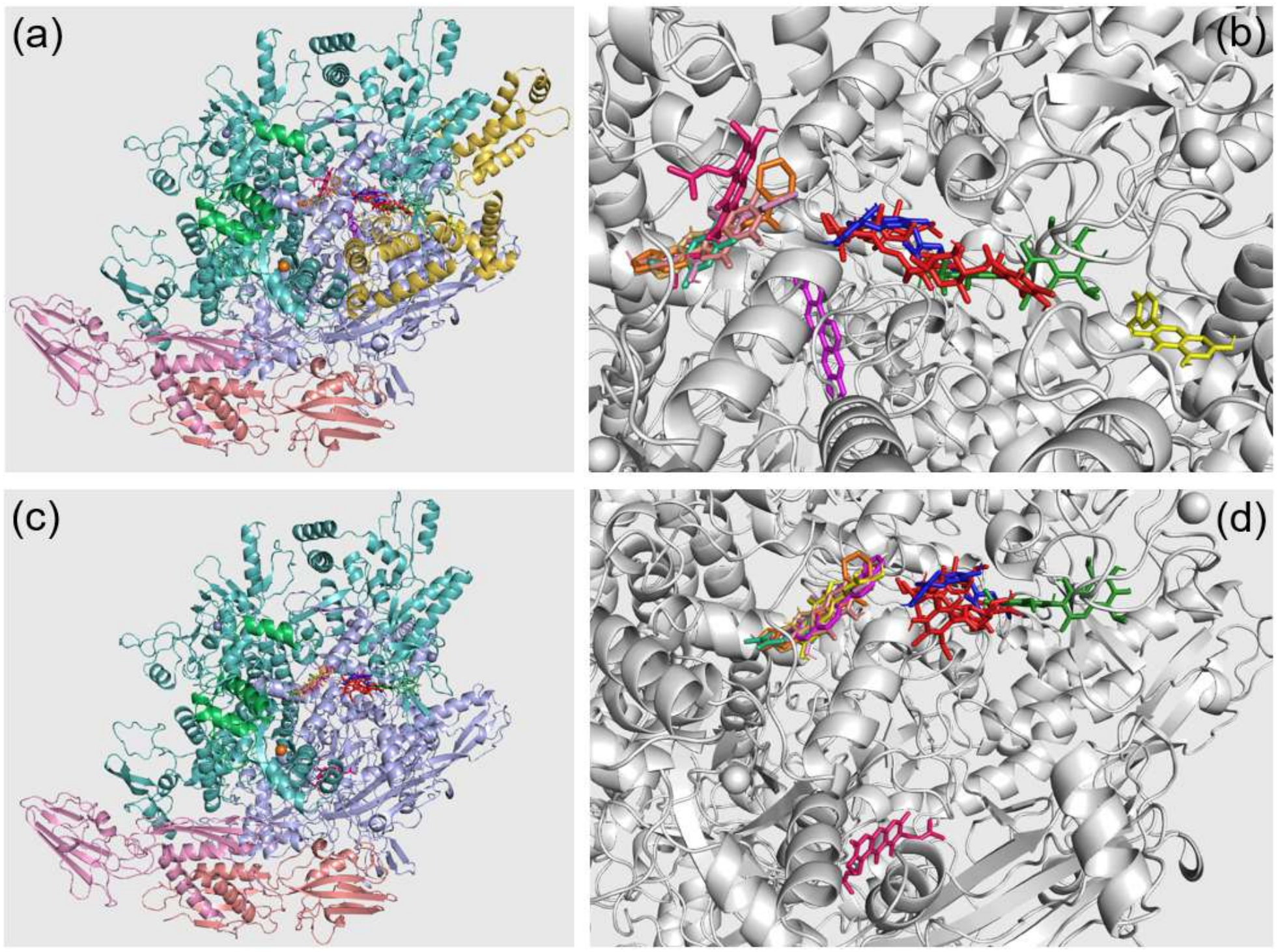
Predicted binding sites of selected natural phytochemicals in the multi-subunit structure of *C. difficile* RNAP enzyme. **(a)** Ribbon diagram of the RNAP holoenzyme and best-ranked docking poses of the first-line antibiotic fidaxomicin and ten selected phytochemicals. The enzyme subunits α_1_, α_2_, β, β’, ω, and σ (SigA) are coloured salmon, pink, light blue, light purple, green and yellow, respectively. **(b)** Wider view of the predicted binding positions of fidaxomicin (red), sophoraflavanone-G (blue), gossypol (green), α-mangostin (dark pink), quercetin (yellow), sanguinarine (magenta), baicalein (pink), piperine (orange), naringenin (salmon), harmol (light orange) and thymoquinone (cyano); protein structure is shown in light grey to aid visualization of ligands. **(c, d)** Molecular dockings of the same above ligands to the *in silico* modelled 3D structure of *C. difficile* RNAP core enzyme. The 3D structure of the *C. difficile* RNAP holoenzyme was obtained from the Protein Data Bank (PDB 7L7B). The 3D structure of the *C. difficile* RNAP core enzyme was modelled by molecular dynamics simulations. Images were prepared using PyMOL 3.1.8 (Schrödinger, LLC).

**Table 3.** Predicted interactions between *C. difficile* RNAP enzyme and selected phytochemicals, according to molecular docking analyses.

| **Ligand** | **ΔG (kcal/mol)** | **H-bonds** | **Interacting residues** | **RNAP subunit** |
|---|---|---|---|---|
| ***RNAP holoenzyme*** **<sup>1</sup>** |  |  |  |  |
| Fidaxomicin | -9.35 | 4 | Gln55, Lys56, Asp57, Ser85, Lys86, Arg89, Leu238, Pro240, Leu283, Met319, Arg326, Leu1071, Thr1073, Val1143 | β, β′, σ |
| Sophoraflavanone-G | -8.47 | 6 | Arg89, Asp237, Pro240, Arg326, Gln329, Leu1071, Val1072, Asp1115, Val1116 | β, β′ |
| Gossypol | -8.20 | 3 | Leu39, Gln55, Arg88, Asp237, Leu1071, Val1072 | β, β′ |
| Sanguinarine | -9.03 | 1 | Asp292, Asp297, Phe298, Gln324, Arg335, Gly1078 | β, β′, σ |
| Quercetin | -8.12 | 4 | Leu37, Leu39, Ile226, Gly247, Phe249, Lys275, Ile276, Gln278 | β, β′, σ |
| α-Mangostin | -8.50 | 2 | Glu3, Val1111, Asp1115, Arg1121, Ile1132, Pro1135 | β, β′ |
| Baicalein | -8.35 | 2 | Val1111, Asp1115, Val1117, Gly1118, Gly1136 | β |
| Piperine | -8.10 | 2 | Ser462, His1103, Val1111, Gly1118, Glu1134, Pro1135 | β, β′ |
| Naringenin | -8.55 | 1 | Val1111, Asp1115, Arg1121, Glu1134, Gly1136 | β, β′ |
| Harmol | -8.00 | 2 | Ser462, Glu1106, Val1111, Asp1115, Gly1136, Pro1138 | β, β′ |
| Thymoquinone | -6.66 | 1 | Val1111, Thr1122, Pro1133, Pro1135, Gly1136 | β, β′ |
| ***RNAP core enzyme*** **<sup>2</sup>** |  |  |  |  |
| Fidaxomicin | -10.02 | 5 | Lys84, Lys86, Arg89, Leu238, Pro240, Met319, Arg326, Gln329, Leu1071, Val1072, Thr1073, Val1116, Val1117, Val1120, Arg1121, Val1143 | β, β′ |
| Sophoraflavanone-G | -8.33 | 5 | Asp237, Pro240, Arg326, Gln329, Leu1071, Val1072, Asp1115 | β, β′ |
| Gossypol | -8.31 | 2 | Phe47, Gln55, Arg88, Arg89, Asp237, Pro240, Val242 | β, β′ |
| α-Mangostin | -8.77 | 1 | Lys360, Lys434, Tyr808, Pro893, Glu896, Val1057, Leu1061, His1062, Ala1063, Lys1080 | β, β′ |
| Quercetin | -8.06 | 2 | Val1111, Asp1115, Val1117, Arg1121, Pro1133, Pro1135, Gly1136 | β |
| Sanguinarine | -9.73 | 0 | Val1111, Val1117, Pro1133, Pro1135, Ile1137, Pro1138 | β |
| Baicalein | -8.53 | 2 | Val1111, Asp1115, Val1117, Gly1118, Pro1133, Gly1136 | β |
| Piperine | -8.45 | 1 | Ser462, His1103, Val1111, Gly1118, Pro1135 | β, β′ |
| Naringenin | -8.71 | 2 | Val1111, Asp1115, Lu1134, Pro1135, Gly1136, Ile1137 | β |
| Harmol | -8.17 | 1 | Ser462, Val1111, Asp1115, Pro1135, Gly1136, Pro1138 | β, β′ |
| Thymoquinone | -6.92 | 2 | Ser462, His1103, Glu1107, Thr1110, Val1111, Glu1134, Pro1135 | β, β′ |

<sup>1</sup> Experimentally determined 3D structure retrieved from the Protein Data Bank (PDB 7L7B). <sup>2</sup> *In silico* modelled 3D structure obtained by molecular dynamics simulations.

All phytochemicals exhibited strong putative bindings to the *C. difficile* RNAP holoenzyme, with docking scores near to that exhibited by FDX in most cases. Notably, the highly bactericidal phytochemicals sophoraflavanone-G and gossypol bound to the enzyme in the FDX binding pocket, which could suggest a similar RNAP inhibition mechanism. Curiously, the four phytochemicals which exhibited slight or inapparent antimicrobial effect *in vitro* against *C. difficile*, i.e., piperine, naringenin, harmol and thymoquinone, but also α-mangostin and baicalein shared the same putative binding site, with interacting residues almost exclusively located in subunit β. At least two of these plant-derived compounds (i.e., sanguinarine and quercetin) performed molecular interactions with the housekeeping σ factor SigA. The predicted interaction models of some phytochemicals like sophoraflavanone-G, quercetin and gossypol indicated an abundance of hydrogen bonds with interacting residues, suggesting specific and stable interactions. The absence of hydrogen bonds in ligands with favourable binding energy suggests that these molecules might bind primarily through hydrophobic or π-π stacking interactions, without forming stable polar interactions. This could translate to lower specificity and potentially a higher risk of off-target effects (Table 3, Supplementary Figures S2, S3).

In contrast to the *C. difficile* RNAP holoenzyme, of which 3D structure has been resolved [61] and it is accessible in the PDB database, the structure of the *C difficile* RNAP core enzyme remains unresolved. It has been experimentally demonstrated that beyond the simple addition of a new subunit, the binding of the σ factor to the bacterial RNAP core enzyme to form the RNAP holoenzyme during transcription initiation triggers little conformational changes in the overall structure of the core enzyme [62]. In order to predict putative novel binding sites of phytochemicals in the *C. difficile* RNAP core enzyme not previously observed in our studies with the holoenzyme, we modelled the RNAP core enzyme structure by molecular dynamics simulations from the experimentally resolved structure of *C. difficile* RNAP holoenzyme (PDB 7L7B), excluding the polypeptide chain corresponding to the σ factor SigA.

Despite the absence of the σ factor in the *C. difficile* RNAP multi-subunit structure triggered expected changes in the best-ranking poses of certain phytochemicals, all the previously analysed plant-derived ligands retained high docking scores, with ΔG values lower than -8.0 kcal/mol in most cases (Figure 3c, d, Table 3). Exclusion of the σ factor specially affected the interactions previously observed by sanguinarine and quercetin with the RNAP holoenzyme, where several SigA residues appeared interacting with these two phytochemicals. Consequently, these two binding sites disappeared in the RNAP core enzyme structure, and both phytochemicals, sanguinarine and quercetin, bound to the protein at the same pocket of piperine, naringenin, harmol, thymoquinone, and baicalein in the subunit β. In addition, the exclusion of the σ factor in the RNAP structure led to the occurrence of a novel putative high affinity binding site for α-mangostin, interacting with new residues of the subunits β and β’ (Figure 3c, d, Table 3, Supplementary Figures S4, S5).

## 3. Discussion

Prevalence and severity of *C. difficile* infection (CDI) have dramatically increased worldwide over the last three decades [2,3]. Current international guidelines recommend only three antibiotics for CDI management, namely fidaxomicin, vancomycin and metronidazole [25], but among these antimicrobials, only the narrow-spectrum macrocyclic antibacterial fidaxomicin (FDX) preserves the intestinal microbiome during and after treatment of CDI and reduces recurrence episodes [61,63]. Despite clinical isolates of *C. difficile* resistant to FDX are still uncommon, the high frequency of use of this first-line antibiotic in current clinical practice and consequently, the selection pressure for antimicrobial resistance development, become to contribute to the emergence of *C. difficile* strains with reduced FDX susceptibility [29,64].

Hence, it is just a matter of time before current antimicrobial strategies for the effective management of *C. difficile* recurrent infections begin to become ineffective against certain isolates.

Traditional medicine and plant-derived natural products have demonstrated substantial healing effects against CDI *in vivo* [45,65,66], while several studies have shown noticeable antimicrobial actions of certain plant-extracts and purified phytochemicals against *C. difficile in vitro* [44,46,67–69]. In the present study, we provide new evidences of the extraordinary potential of plant-derived natural products as source of novel and highly effective antimicrobials against CDI. Among the 22 phytochemicals evaluated *in vitro* in this work, at least four molecules (sophoraflavanone G, α-mangostin, sanguinarine and gossypol), demonstrated high bactericidal activities against different strains *C. difficile* (MBC ≤ 16 mg/L). Notably, two polyphenolic compounds, sophoraflavanone G and α-mangostin, appeared as potent as the first-line antibiotic vancomycin (MBC ≤ 2 mg/L) against all the *C. difficile* strains tested. Sub-inhibitory concentrations of sophoraflavanone G, α-mangostin and sanguinarine markedly reduced *in vitro* the production of both toxin A (TcdA) and toxin B (TcdB) in the toxigenic multidrug-resistant strain *C. difficile* strain 630, while at least 6 bactericidal phytochemicals including sophoraflavanone G, sanguinarine, α-mangostin and gossypol, but also the less effective baicalein and quercetin, exhibited additive effect in combination with vancomycin in their antimicrobial action against *C. difficile*.

Since most phytochemicals constitute naturally occurring secondary metabolites that act primarily as natural chemical defences of plants against abiotic environmental stresses and pesticides, but also against insects, herbivores and microbial pathogens [70], it is not surprising that these molecules exhibit noticeable antimicrobial effects against certain clinically relevant pathogens and constitute valuable sources of novel antibiotic, antifungal, antiparasitic and/or antiviral drugs [51,53]. In addition, the structure and physicochemical properties of some phytochemicals contribute to their antimicrobial effects, and sometimes improve, increase or stabilize the molecular damage exerted by these natural bioactive compounds on essential cellular structures, enzymes and/or metabolic routes [71]. In our study, most of those phytochemicals that exhibited high bactericidal activities against *C. difficile* (sophoraflavanone G, α-mangostin, sanguinarine and gossypol) have physicochemical properties that predict a favourable lipophilicity and good permeation capacity of bacterial membrane (log *P* around 2 to 4, TPSA < 140 Å) [72]. The high number of H-bond donors and a TPSA of 155.52 Å in gossypol could be negatively influencing its antimicrobial and anti-virulence activities in comparison to the other highly bactericidal phytochemicals. Notably, the two most potent anti-*C. difficile* phytochemicals, sophoraflavanone G and α-mangostin, stand out by the presence of prenyl side chains and several hydroxyl groups in their structures; this combination of hydrophilic hydroxyl groups and lipophilic prenyl chains contributes to strong affinity for lipid bilayers, enabling membrane interaction and penetration, but also promotes specific and stable interactions with bacterial wall and proteins [73,74].

Sophoraflavanone G is a prenylated flavonoid produced by plants of the genus *Sophora*, which includes some prominent species extensively used in Asian traditional medicine such as *S. flavescens*, *S. exigua*, and *S. japonica* [75,76]. This plant-derived naturally occurring molecule is known to possess a wide range of pharmacological properties, including anti-inflammatory, antitumor, neuroprotective, anti-diabetic, and antimicrobial effects [73,77]. Sophoraflavanone G exhibited strong antibacterial properties against both Gram-positive [78–84], and Gram-negative [85–87] pathogens; but also against fungal microorganisms [88] and parasitic protozoans [89]. As occurs with other flavonoids [50,90], the antimicrobial activity of sophoraflavanone G appears to rely on a multifactorial and possibly synergistic action on several essential cellular processes of the microorganism with a broad-spectrum of cell targets. In this respect, different experimental evidences suggested that this flavonoid primarily disturbs the cytoplasmic membrane function and integrity [79,85,91,92], but also destroys the cell wall [84], disrupts bacterial proton motive force and ATP synthesis [85,86], inhibits DNA and RNA biosynthesis [85], and induces ROS production [86,92]. Besides these antimicrobial activities, sophoraflavanone G has also demonstrated antivirulence actions on certain pathogenic bacteria, including suppression of biofilm formation [79,86,92], disturbances of chemotaxis and motility [86], as well as detriment in the biosynthesis of exopolysaccharide and extracellular enzymes [86]. To the best of our knowledge, there are no prior experimental results regarding antimicrobial or antivirulence activities of sophoraflavanone G against *C. difficile*. However, despite the potent bactericidal activity exerted by this flavonoid on different strains of *C. difficile* in our studies (MBC = 2 µg/mL), sophoraflavanone G appeared toxic from 4 to 64 µg/mL (IC_50_ = 3.2 ± 0.4 µg/mL) on human peripheral mononuclear cells [93]. This fact suggests a narrow therapeutic index of this phytochemical if used as an antimicrobial, with a high probability of toxicity in its therapeutic concentration range.

The prenylated xanthone α-mangostin is a natural phytochemical present in the pericarp of the edible fruit of the mangosteen tree (*Garcinia mangostana*), an evergreen plant native to Island Southeast Asia highly used in traditional medicine for wound healing and treatment of different maladies, including inflammation, diarrhoea, dysentery, ulcers, and diabetes [94–96]. Xanthones constitute the major secondary metabolites of this plant, with the most abundant representatives being α-mangostin, β-mangostin, and γ-mangostin [97]. Numerous experimental evidences support the anti-oxidant, anti-proliferative, anti-inflammatory, anti-carcinogenic, neuroprotective, hypoglycaemic, and antimicrobial activities of these molecules [95,98–102]. α-Mangostin is the most abundant and primary active xanthone in the mangosteen fruit pericarp, making up approximately 69% of the total xanthone content followed by γ-mangostin, found at around 18% [103]. α-mangostin has demonstrated potent antibacterial [54,102,104–106], antifungal [102,107], antiprotozoal [102,108], and antiviruses [109–111] activities. As other phytochemical, the bactericidal effect of α-mangostin primary results of disruption of cytoplasmic membrane leading to cell lysis [74,112].

Furthermore, this plant-derived xantone exhibited antivirulence effects on different clinically relevant pathogen, including staphylococci [54,106], *Pseudomonas aeruginosa* [113], *Acinetobacter baumannii* [114], and *Streptococcus mutans* [115], among others. Our findings are in agreement with previous studies of Stolz and co-workers, who demonstrated potent *in vitro* antimicrobial activity of α-mangostin against *C. difficile* via membrane disruption [116,117]. Although *in silico* and *in vivo* analyses suggested a favourable ADME profile and low toxicity of α-mangostin [118,119], a diet containing 0.1% of this xanthone exacerbated experimental colitis and promoted gut dysbiosis in mice [120]. Therefore, the use of α-mangostin as novel antimicrobial or adjuvant of first-line antibiotics in combinatory therapies against CDI will require further investigations.

Sanguinarine is a quaternary benzophenanthridine alkaloid isolated from different plants used in traditional medicine across the world, including *Sanguinaria canadensis*, *Zanthoxylum nitidum,* and *Macleaya cordata*, among others [121–123]. For centuries, *S. canadensis* (commonly known as “bloodroot”) has been extensively used by Native American people to treat a variety of symptoms and conditions, including pain, fever, cold, congestion, vomiting, rheumatism, burns and wound infections, but also diphtheria and haemorrhagic tuberculosis. This perennial, herbaceous flowering plant stands out for its alkaloid content, especially in the plant rhizome, where sanguinarine constitutes the major bioactive alkaloid [121]. Sanguinarine has been proven to possess broad-spectrum biological activities, and its antimicrobial, anticancer, hypotensive, antiplatelet, antioxidant, neuroprotective, anti-inflammatory, and immunomodulatory effects have been well-documented [124–129]. Substantial progress on deciphering the mechanisms of action of this alkaloid has been carried out [55,124,130,131]. Sanguinarine is converted to dihydrosanguinarine *in vivo* [132], and this natural derivative retains most of the pharmacological activities observed in its biosynthetic precursor [133]. Sanguinarine exhibited strong antimicrobial activities against both Gram-positive and Gram-negative, and this antibacterial capability appears to occur by disrupting the cell membrane and cell wall integrity, but also by inhibiting key physiological processes including DNA replication, RNA transcription, and protein biosynthesis [124]. As far as we know, no prior studies have been conducted on the antimicrobial activity of this phytochemical or of plant extracts containing it against *C. difficile*. Safety of sanguinarine for pharmacological use results controversial [130], which implies the necessity of further studies about this concern.

Gossypol is a naturally occurring polyphenolic compound derived from the seeds, roots, and stems of the cotton plant (*Gossypium* spp.), with recognized toxicity in animals and humans [134,135]. Gossypol contains a binaphthalene core structure with two reactive aldehyde groups, which can easily bind to cellular proteins via aldehyde-amino group linkage leading to enzyme inactivation, oxidative stress and mitochondrial dysfunction [135–137]. The toxic effects of dietary gossypol are cumulative, and animals could suffer gossypol poisoning with damage in several organs and even death after ingestion of cottonseeds for several weeks [135]. In humans, gossypol has been used as male contraceptive due to its detrimental effects on spermatogenesis [135,138]. Despite its inherent toxicity, gossypol has attracted considerable attention in recent years because of its potential therapeutic application as anticancer, anti-inflammatory, antioxidant, and antimicrobial agent [139–141]. No previous reports have been found about the antimicrobial and/or antivirulence effect of gossypol against *C. difficile*. Du and co-workers showed a noticeable inhibitory effect of gossypol acetate on Gram-positive bacteria like *Bacillus subtilis* and methicillin-resistant *Staphylococcus aureus*, exhibiting MIC values in the range of 4 to 8 µg/mL [58].

However, the same authors observed an IC_50_ = 6.6 µg/mL of this phytochemical on the human liver cancer cell line HepG2. These results indicate a very high toxicity of this natural compound, and strongly limit its pharmacological use as antimicrobial. Since the chemical structure of gossypol drives its toxicity, rational structural modification must be carried out on this compound to make it suitable for therapeutic applications. At present, gossypol constitutes a valuable scaffold for the generation of a variety of semisynthetic derivatives that retain its potential therapeutic benefits with less toxicity [142–144].

Furthermore, several nanocarrier-based drug delivery systems are under investigation in order to improve the gossypol’s therapeutic index [141,143,145]. Previously evaluated phytochemicals like baicalein (a naturally occurring flavone isolated from *Scutellaria* spp.) [47,48,146], berberine (an alkaloid found in the roots and rhizomes of several plants, particularly *Berberis* spp.) [48,147], and curcumin (the main bioactive polyphenol in *Curcuma longa*) [69,148] exhibited only moderate to slight antimicrobial activities against *C. difficile* in our determinations, with MBC values ranging from 16 mg/L to more than 64 mg/L.

It has been recognized that the antibacterial action of most phytochemicals is a consequence of a multi-target effect on bacterial physiology, causing lethal damages to indispensable cell structures like cytoplasmic membrane or cell wall, but also inactivating key metabolic processes and essential enzymes [51,71]. We observed here that certain phytochemicals exerted both potent bactericidal activities but also significant inhibition of *C. difficile* toxin production at sublethal concentrations. These findings led us to believe that these natural bioactive compounds could be target the essential activity of the *C. difficile* RNA polymerase (RNAP), thereby affecting simultaneously cell viability at MIC concentrations and transcription of key virulence genes at sub-MIC levels. To verify this hypothesis, we analysed *in silico* the occurrence of putative binding sites for 10 different phytochemicals in the experimentally resolved 3D structure of the

*C. difficile* RNAP holoenzyme (PDB 7L7B), but also in the computationally modelled structure of the RNAP core enzyme, obtained by molecular dynamics simulations. Molecular docking analyses predicted putative binding sites for all the analysed phytochemicals in both RNAP holoenzyme and RNAP core enzyme, with docking scores near to that exhibited by the *C. difficile* RNAP native ligand fidaxomicin in most cases. The plant-derived naturally occurring molecules evaluated in our analyses occupied different putative binding sites in the RNAP structure, which could implicate diverse impact on the enzyme activity. RNAP constitute a highly validated and druggable target for the development of novel antimicrobials [149,150]. Several antibiotics used in clinical practice target bacterial RNAP, including rifamycins, sorangicin, streptolydigin, tagetitoxin, myxopyronins [151], and the narrow-spectrum anti-*C. difficile* first-line antibiotic fidaxomicin [61]. Phytochemicals have been previously reported as potential inhibitors of bacterial and viral RNAPs [152–154]. Our *in silico* approach supports the hypothesis that *C. difficile* RNAP could be a molecular target for bactericidal and/or antivirulence phytochemicals. Further analyses must be conducted to experimentally validate the direct inhibitory effect of these plant-derived molecules on the *C. difficile* RNAP activity.

Overall, the results presented here highlight the therapeutic potential of medicinal plants and plant-derived bioactive compounds as effective antimicrobials. Given their strong antibacterial and/or antivirulence properties but their inherent cytotoxicity, some phytochemicals constitute valuable scaffolds that could be used as leads for future drug design and development.

## 4. Materials and Methods

### 4.1. Bacterial strains and culture conditions

*C. difficile* strains 630 (DSM 27543) and R20291 (DSM 27147) were purchased from the Leibniz Institute DSMZ-German Collection of Microorganisms and Cell Cultures GmbH (Brunswick, Germany). *C. difficile* hypervirulent strain 897605 (*tcdA*+, *tcdB*+, *cdtA*+) was isolated from stool samples at University Clinic Hospital Lozano Blesa (Zaragoza, Spain). All *C. difficile* strains were routinely grown on BHIS medium containing brain heart infusion broth (OXOID, Basingstoke, United Kingdom) supplemented with 5 g/L yeast extract (PanReac AppliChem, Barcelona, Spain), 10 mg/L hemin (Thermo Fisher Scientific, Waltham, USA), and 1 g/L L-cysteine (Thermo Fisher Scientific). Medium were solidified by adding 1.5% (w/v) agar when needed. Cultures were incubated for 24-48 h at 37 °C under anaerobic conditions in a 2.5 L anaerobic jar containing the AnaeroGen^TM^ Atmosphere Generation System (OXOID). For certain experiments, bacteria were grown in Mannitol broth (MB) containing 4% (w/v) proteose peptone (Merck KGaA, Darmstadt, Germany), 0.5% (w/v) sodium phosphate dibasic, 0.1% (w/v) potassium phosphate monobasic, 0.2% (w/v) sodium chloride, 0.01% (w/v) magnesium sulphate, 0.6% (w/v) mannitol, 0.003% (w/v) neutral red, and 0.1% (w/v) L-cysteine, pH 7.3 ±0.2. Media were sterilized by autoclaving at 121°C for 20 min. L-cysteine was separately sterilized by passage through 0.22 μm filter and added to autoclaved media cooled to approximately 65°C. All culture media were pre-reduced by incubation overnight under anaerobic atmosphere prior to use in all experiments.

### 4.2. Chemicals

All plant-derived natural compounds evaluated in this work, with the exception of naringenin, were purchased from Thermo Fisher Scientific. Naringenin, metronidazole (MTZ), fidaxomicin (FDX), vancomycin (VAN), tetracycline (TET) and erythromycin (ERY) were purchased from Merck KGaA. For their evaluation as antimicrobials, stock solutions of each compound were prepared at 25.6 g/L in 100% dimethyl sulfoxide (DMSO) and stored at −20 °C until use.

### 4.3. Minimal inhibitory and bactericidal concentrations

Minimal inhibitory concentrations (MICs) were determined by the broth microdilution method as previously described [155], with slight modifications. *C. difficile* strains were grown in pre-reduced BHIS agar plates under anaerobic conditions for 24-48h at 37 °C. Bacterial suspensions were prepared immediately before use by resuspending the agar growth in pre-reduced Mannitol broth (MB) and adjusted to an optical density at 600 nm (OD_600_) of 0.01 (∼10^6^ colony forming units (CFU) per mL). Next, 100 µL of this inoculum was added to all wells of a sterile 96-well flat-bottom microtiter plate containing 100 µL of two-fold serially diluted phytochemicals in pre-reduced MB, in order to test each compound in a concentration range from 64 to 0.12 mg/L. Mixtures of bacteria with the same amount of DMSO (vehicle) instead phytochemical were incubated under the same conditions and included as controls in all determinations. Plates were incubated under anaerobic conditions at 37 °C for 48h. Growth of *C. difficile* in MB turns the neutral red indicator from red to yellow due to the organism metabolizes amino acids by Stickland fermentation causing an increase in the pH [156,157]. MIC values were defined as the lowest concentration of compound that completely inhibited the visible growth of bacteria.

For minimal bactericidal concentration (MBC) determination, 10 μL aliquots of two dilutions around the MIC value were seeded on pre-reduced BHIS plates and incubated at 37 °C under anaerobic conditions for 72h. MBC was defined as the lowest concentration of the antimicrobial that prevented the growth of ≥ 99.9% of *C. difficile* cells. Each MIC and MBC experiments were performed at least twice in triplicate in order to confirm the results.

### 4.4. Checkerboard assay

The potential adjuvant effect of selected bactericidal phytochemicals on the vancomycin antimicrobial activity against *C. difficile* 630 was evaluated by the checkerboard assay [90,158]. Phytochemicals were two-fold serially diluted (128 to 2 mg/L) in pre-reduced MB medium along the columns (vertically) of a sterile 96-well flat-bottom microtiter plate (plate 1). Vancomycin was two-fold serially diluted (32 to 0.03 mg/L) in the same culture medium along the rows (horizontally) of a second sterile 96-well microtiter plate (plate 2). Next, a matrix of both antimicrobial gradients was prepared in a third 96-well microtiter plate by mixing 50 μL of the content of each well of plate 1 with 50 μL from the same well of plate 2, leaving the first row and the last column without adding any mixture, resulting in 77 unique combinations of both compounds. The first column and the last row of plate 3 contained serial dilutions of only one of each compound in 100 μL of MB medium. Subsequently, freshly prepared bacterial suspension of *C. difficile* 630 diluted to OD_600_ of 0.02 (∼2 × 10^6^ CFU/mL) in MB medium was added to all wells of the plate, which was incubated for 48 h at 37 °C under anaerobic conditions. DMSO (vehicle) instead antimicrobials was included as control in all assays (in the well shared by the first column and the last row of plate 3). Each tested panel was performed at least twice in order to confirm the results.

In the 96-well incubated plate, the first column showed the MIC of the phytochemical (PHYTO), and the last row showed the MIC of vancomycin (VAN). The interaction between the tested antimicrobial agents was determined by calculating the fractional inhibitory concentration index (FICI) as: FIC_VAN_ (MIC_VAN_ in the presence of phytochemical/MIC_VAN_ alone) + FIC_PHYTO_ (MIC_PHYTO_ in the presence of VAN/MIC_PHYTO_ alone). Values of FICI ≤ 0.5, 0.5 < FICI ≤ 1, 1 < FICI ≤ 4, and FICI > 4 were considered as indicative of synergistic, additive, neutral, or antagonist interactions, respectively [90,158].

### 4.5. Toxin inhibition assay

The ability of selected phytochemicals to inhibit toxin production (TcdA and TcdB) was determined as previously described [159], by using the enzyme-linked immunosorbent assay (ELISA) TGC-E002-1 kit (tgcBIOMICS GmbH, Bingen, Germany). Briefly, *C. difficile* 630 was grown on BHIS agar overnight at 37°C under anaerobic conditions. A sample of cells was diluted in BHIS broth to an OD_600_ of 0.1 (∼10^7^ CFU/mL), and 0.5 mL of this fresh bacterial suspension was added to 4.5 mL of pre-reduced BHIS broth containing 0.5 × MIC of each phytochemical. A same amount of DMSO (vehicle) instead of the natural products was included as a control. Cultures were incubated at 37 °C under anaerobic conditions for 48 h. After this incubation, a portion of cultures were serially diluted and plated on BHIS agar to determine bacterial counts. For quantification of secreted toxins by ELISA, the supernatants were collected by centrifugation and evaluated immediately or stored at -70 °C. Measurements of optical densities at 450 nm and 620 nm were performed using a Tecan Sunrise microplate reader (Tecan Trading AG, Switzerland). Experiments were performed twice in triplicate. Statistical analyses were carried out using an unpaired Student’s *t*-test by GraphPad Prism 8.0.1 (GraphPad Prism Inc., La Jolla, CA, USA). Results were considered statistically significant at a *p* value < 0.05.

### 4.6. Molecular docking analyses

Phytochemical molecules were drawn using Avogadro v1.99.0 [160], and their geometry underwent pre-optimization with Merck Molecular Force Field (MMFF) [161] within the same program. The pre-optimized structures were saved in .xyz format and subjected to geometry optimization using the B3LYP/DEF2-TZVPP [162] quantum method implemented in Orca v6.1.1. [163]. The global minimum was verified by checking the imaginary frequencies for each compound. Subsequently, the ligands were prepared for docking experiments using AutoDock Tools v1.5.7 [164].

The 3D structure of the *C. difficile* RNA polymerase holoenzyme (7L7B) was retrieved from the Protein Data Bank (https://www.rcsb.org/). The protein was prepared for docking by adding hydrogen atoms at pH 7.4 and removing water molecules located outside the active site. Grid coordinates were determined based on the centre of mass of the reference ligand (x=151.026, y=167.079, z=125.466), and the grid dimensions were set to 50×60× 60 Å^3^. All docking experiments were realized with a grid spacing of 0.375 Å and the number of modes was 30, with an exhaustiveness of 300 using Autodock Vina v1.2.5. [165].

The 3D structure of the *C. difficile* RNA polymerase core enzyme was modelled from the holoenzyme structure. Thus, the chain F in PDB 7L7B, which corresponds to the *C. difficile* σ factor SigA, was removed from the complete protein using UCSF ChimeraX v1.12. [166]. Once chain F was removed, the protein underwent 5,000 steps of energy minimization using the CHARMM36 force field [167] and the NAMD v3.0.3 software [168]. The final frame from the 5,000 energy minimization steps was selected for the docking experiments, following the same procedure used for the RNA polymerase holoenzyme.

The reproducibility of the docking experiments results was verified by calculating the root-mean-square deviation (RMSD) between our ligands and fidaxomicin using the LigRMSD server 1.0 program [169]. Docking images were prepared using Pymol v3.1.8 (Schrödinger, LLC, New York, USA). The interactions between *C. difficile* RNA polymerase residues and ligands were analysed and visualized using BIOVIA Discovery Studio Visualizer (Dassault Systèmes, Paris, France).

## Author Contributions

Conceptualization, A.G.; methodology, A.G., E.F.-M, J.C., P.I., K.M.-U., E.A. and J.B.; validation, A.G., E.F.-M, J.C., P.I., K.M.-U., E.A. and J.B.; formal analysis, A.G., E.F.-M, J.C., P.I., K.M.-U., E.A. and J.B.; investigation, A.G., E.F.-M, J.C., P.I., K.M.-U., E.A. and J.B.; resources, A.G., S.A., K.M.-U. and A.L.; data curation, A.G., E.F.-M, J.C., P.I., K.M.-U., E.A. and J.B.; writing—original draft preparation, A,G.; writing—review and editing, A.G., E.F.-M, J.C. and K.M.-U.; visualization, A.G., E.F.-M, J.C., P.I. and K.M.-U.; supervision, A.G., S.A. and K.M.-U.; project administration, A.G.; funding acquisition, A.G., and A.L. All authors have read and agreed to the published version of the manuscript.

## Acknowledgments

The authors greatly appreciate the logistic and technical support provided by the Laboratory of Microbiology of the Microbiology Service, University Clinic Hospital Lozano Blesa (Zaragoza, Spain). K.M.-U. acknowledges the partial support of the supercomputing infrastructure of the NLHPC (ECM-02), Powered@NLHPC.

---

**Supplementary Figure S1.**
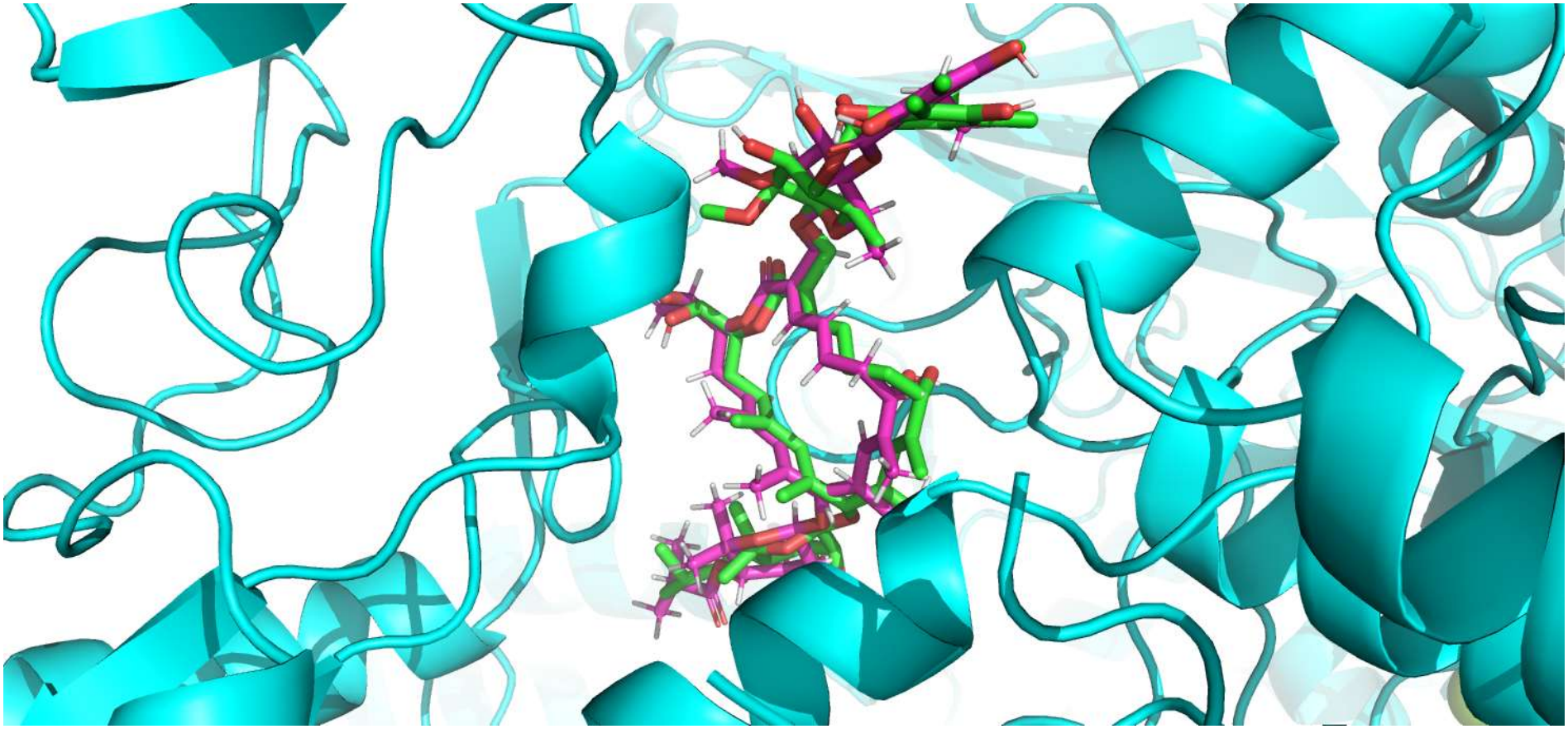
Re-docking of fidaxomicin (FDX) in the *C. difficile* RNA polymerase holoenzyme. The image illustrates the alignment of the best-ranked docking pose of FDX (coloured in pink) compared to the experimentally resolved structure downloaded from the Protein Data Bank (coloured in green). Image was prepared using PyMOL 3.1.8 (Schrödinger, LLC).

**Supplementary Figure S2.**
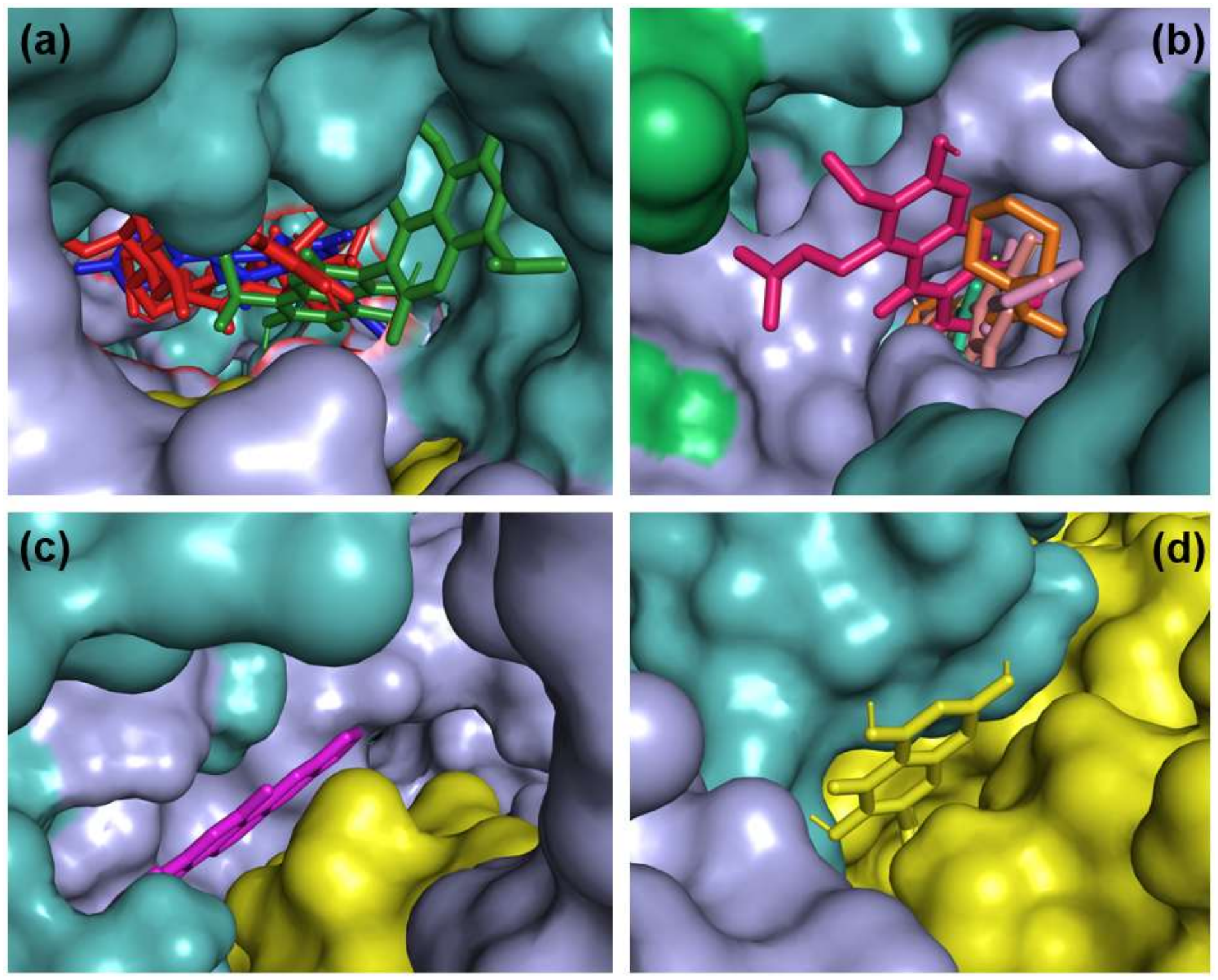
Predicted models of molecular interaction between *C. difficile* RNAP holoenzyme and selected phytochemicals. Surface representation showing the best-ranked docking poses of fidaxomicin, sophoraflavanone-G and gossypol **(a)**, α-mangostin, baicalein, piperine, naringenin, harmol and thymoquinone **(b)**, sanguinarine **(c)**, and quercetin **(d)**. Images were prepared using PyMOL 3.1.8 (Schrödinger, LLC).

**Supplementary Figure S3.**
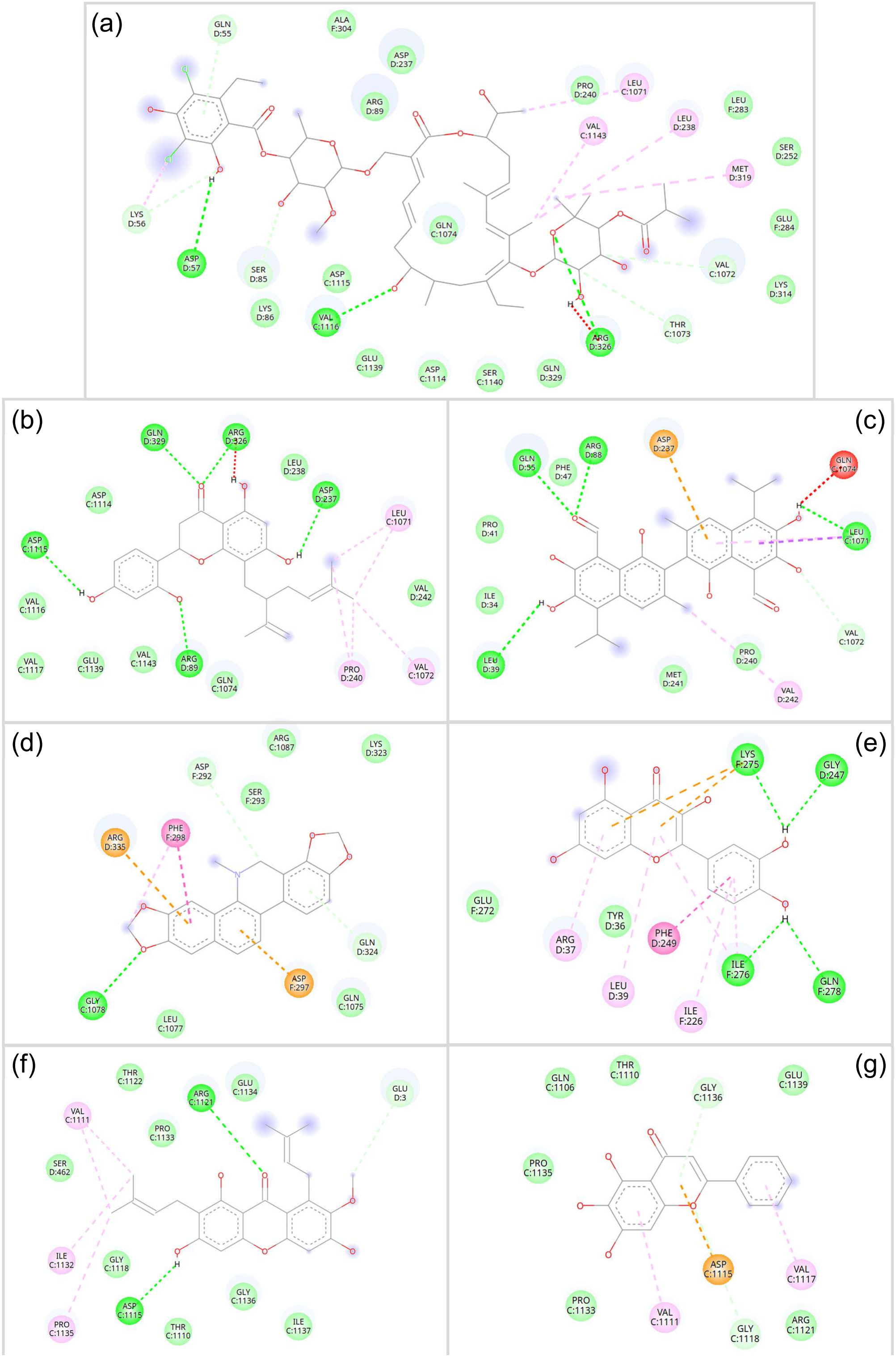
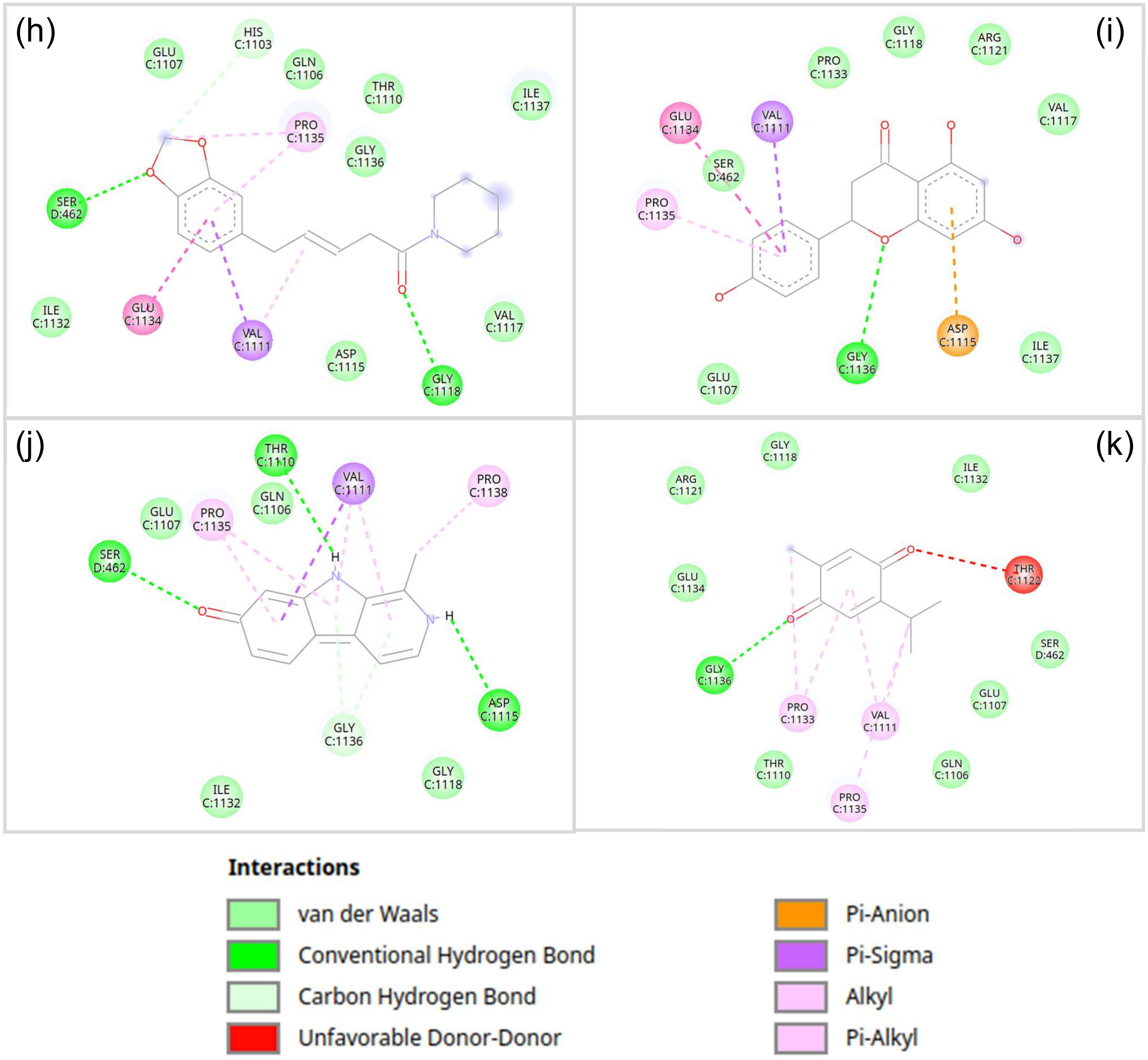
2D protein-ligand interaction diagrams of best-ranked poses of the first-line antibiotic fidaxomicin **(a)** and the phytochemicals sophoraflavanone-G **(b)**, gossypol **(c)**, sanguinarine **(d)**, quercetin **(e)**, α-mangostin **(f)**, baicalein **(g)**, piperine **(h)**, naringenin **(i)**, harmol **(j)** and thymoquinone **(k)**, docked with *C. difficile* RNAP holoenzyme. Balls indicate amino acid residues, showing their three-letter code, chain identifier, and residue number. The type of interaction between ligands and the side chains of residues are represented by balls and dashed lines of different colours, as indicated in the figure legend.

**Supplementary Figure S4.**
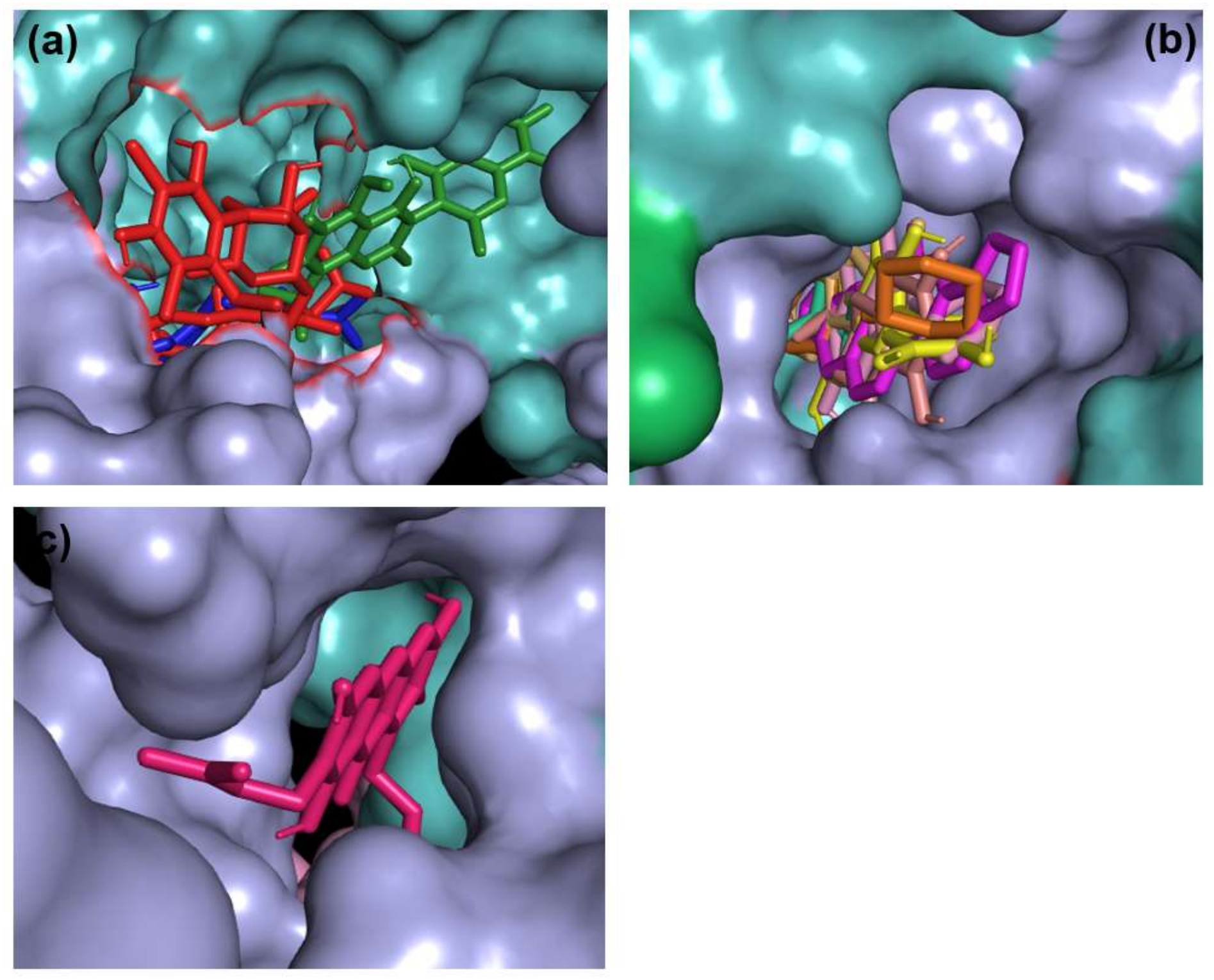
Predicted models of molecular interaction between *C. difficile* RNAP core enzyme and selected phytochemicals. Surface representation showing the best-ranked docking poses of fidaxomicin, sophoraflavanone-G and gossypol **(a)**, α-mangostin, baicalein, piperine, naringenin, harmol, thymoquinone, quercetin **(b)**, and sanguinarine **(c)**. Images were prepared using PyMOL 3.1.8 (Schrödinger, LLC).

**Supplementary Figure S5.**
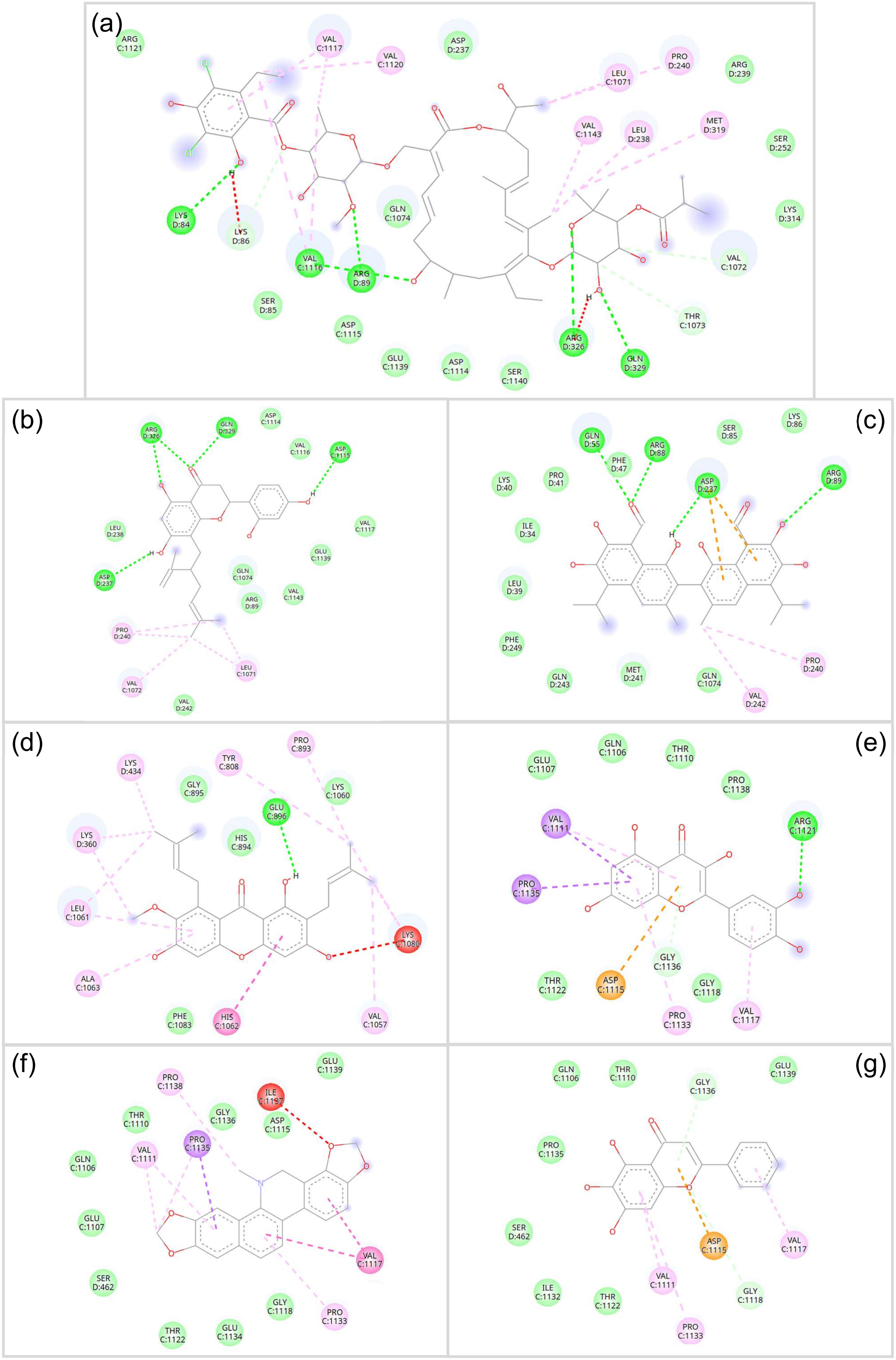
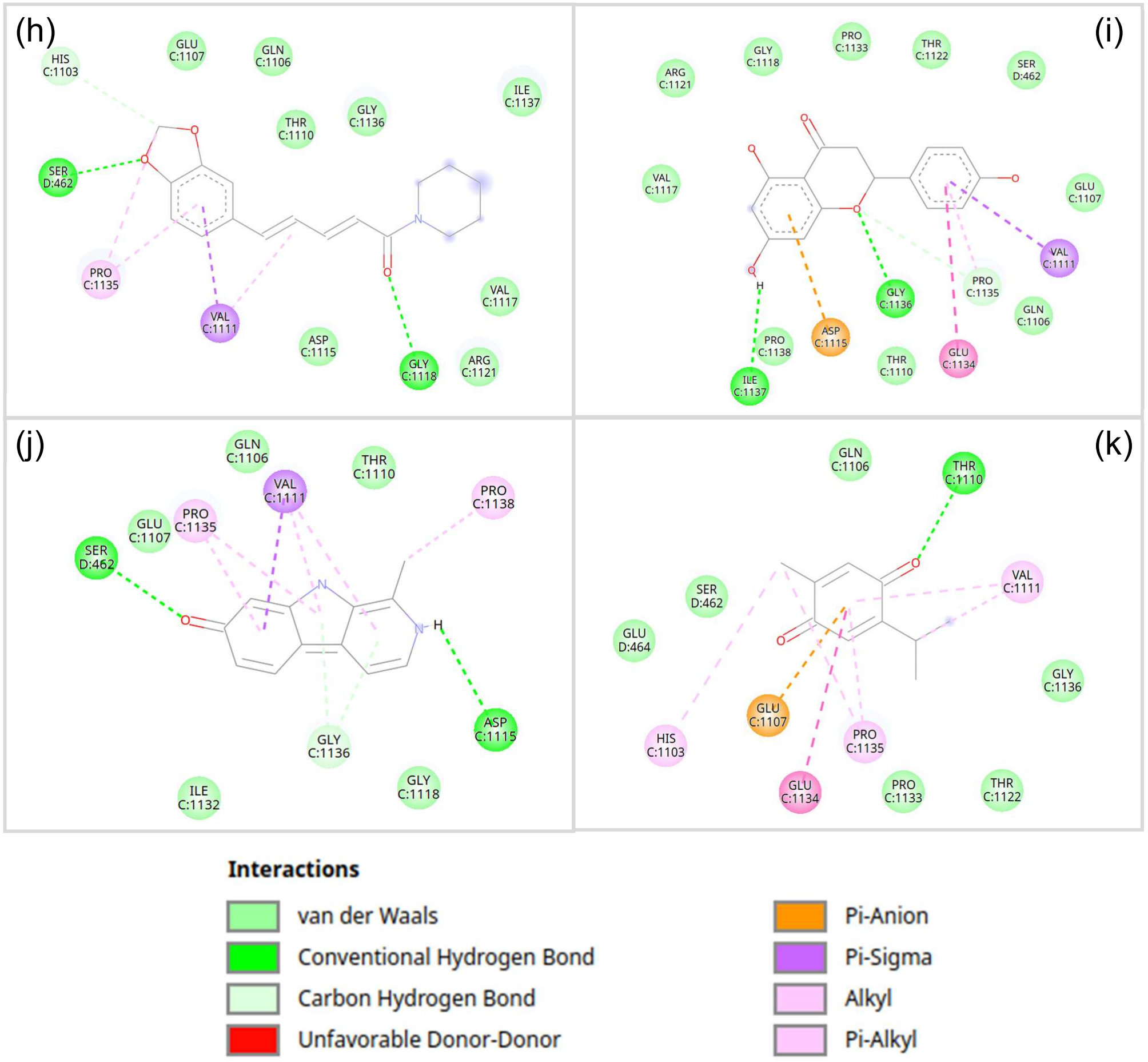
2D protein-ligand interaction diagrams of best-ranked poses of the first-line antibiotic fidaxomicin **(a)** and the phytochemicals sophoraflavanone-G **(b)**, gossypol **(c)**, α-mangostin **(d)**, quercetin **(e)**, sanguinarine **(f)**, baicalein **(g)**, piperine **(h)**, naringenin **(i)**, harmol **(j)** and thymoquinone **(k)**, docked with the modelled structure of *C. difficile* RNAP core enzyme. Balls indicate amino acid residues, showing their three-letter code, chain identifier, and residue number. The type of interaction between ligands and the side chains of residues are represented by balls and dashed lines of different colours, as indicated in the figure legend.

**Supplementary Table S1.** Physicochemical properties of the phytochemicals evaluated in this study.

| **Compound** | **Formula** | **Molecular Weight** | **log *P***<sup>1</sup> | **H-bond donors** | **H-bond acceptors** | **TPSA (Å)**<sup>2</sup> | **Rotatable bonds** |
|---|---|---|---|---|---|---|---|
| Chrysin | C<sub>15</sub>H<sub>10</sub>O<sub>4</sub> | 254.24 | 2.03 | 2 | 4 | 70.67 | 1 |
| Apigenin | C<sub>15</sub>H<sub>10</sub>O<sub>5</sub> | 270.24 | 1.57 | 3 | 5 | 90.90 | 1 |
| Naringenin | C<sub>15</sub>H<sub>12</sub>O<sub>5</sub> | 272.25 | 1.85 | 3 | 5 | 86.99 | 1 |
| Baicalein | C<sub>15</sub>H<sub>10</sub>O<sub>5</sub> | 270.24 | 1.74 | 3 | 5 | 90.90 | 1 |
| Quercetin | C<sub>15</sub>H<sub>10</sub>O<sub>7</sub> | 302.24 | 0.95 | 5 | 7 | 131.36 | 1 |
| Hesperetin | C<sub>16</sub>H<sub>14</sub>O<sub>6</sub> | 302.28 | 1.91 | 3 | 6 | 96.22 | 2 |
| Sophoraflavanone G | C<sub>25</sub>H<sub>28</sub>O<sub>6</sub> | 424.49 | 4.24 | 4 | 6 | 107.22 | 6 |
| Resveratrol | C<sub>14</sub>H<sub>12</sub>O<sub>3</sub> | 228.24 | 2.47 | 3 | 3 | 60.69 | 2 |
| Berberine | C<sub>20</sub>H<sub>18</sub>NO<sub>4</sub>+ | 336.36 | 2.06 | 0 | 4 | 40.80 | 2 |
| Sanguinarine | C<sub>20</sub>H<sub>14</sub>NO<sub>4</sub>+ | 332.33 | 2.39 | 0 | 4 | 40.80 | 0 |
| Matrine | C<sub>15</sub>H<sub>24</sub>N<sub>2</sub>O | 248.36 | 1.82 | 0 | 2 | 23.55 | 0 |
| Piperine | C<sub>17</sub>H<sub>19</sub>NO<sub>3</sub> | 285.34 | 3.06 | 0 | 3 | 38.77 | 4 |
| Harmol | C<sub>12</sub>H<sub>10</sub>N<sub>2</sub>O | 198.22 | 2.30 | 2 | 1 | 48.65 | 0 |
| Aloe-emodin | C<sub>15</sub>H<sub>10</sub>O<sub>5</sub> | 270.24 | 1.49 | 3 | 5 | 94.83 | 1 |
| Thymoquinone | C<sub>10</sub>H<sub>12</sub>O<sub>2</sub> | 164.20 | 1.80 | 0 | 2 | 34.14 | 1 |
| α-Mangostin | C<sub>24</sub>H<sub>26</sub>O<sub>6</sub> | 410.46 | 4.61 | 3 | 6 | 100.13 | 5 |
| Eugenol | C<sub>10</sub>H<sub>12</sub>O<sub>2</sub> | 164.20 | 2.28 | 1 | 2 | 29.46 | 3 |
| Curcumin | C<sub>21</sub>H<sub>20</sub>O<sub>6</sub> | 368.38 | 3.02 | 2 | 6 | 93.06 | 8 |
| Gossypol | C<sub>30</sub>H<sub>30</sub>O<sub>8</sub> | 518.55 | 4.47 | 6 | 8 | 155.52 | 5 |
| Carvacrol | C<sub>10</sub>H<sub>14</sub>O | 150.22 | 2.84 | 1 | 1 | 20.23 | 1 |
| Osthole | C<sub>15</sub>H<sub>16</sub>O<sub>3</sub> | 244.29 | 2.74 | 0 | 3 | 39.44 | 3 |
| Allicin | C<sub>6</sub>H<sub>10</sub>OS<sub>2</sub> | 162.27 | 1.65 | 0 | 1 | 61.58 | 5 |

Molecular properties obtained from the SwissADME web tool (http://www.swissadme.ch/). <sup>1</sup>Log *P* values correspond to consensus Log *P*<sub>o/w</sub> from SwissADME. <sup>2</sup>TPSA, Topological Polar Surface Area.

## References

1. Di Bella, S.; Sanson, G.; Monticelli, J.; Zerbato, V.; Principe, L.; Giuffre, M.; Pipitone, G.; Luzzati, R. *Clostridioides difficile* infection: history, epidemiology, risk factors, prevention, clinical manifestations, treatment, and future options. Clin. Microbiol. Rev. 2024, 37, e0013523, doi:10.1128/cmr.00135-23.

2. Akorful, R.A.A.; Odoom, A.; Awere-Duodu, A.; Donkor, E.S. The global burden of *Clostridioides difficile* infections, 2016-2024: a systematic review and meta-analysis. Infect Dis Rep 2025, 17, doi:10.3390/idr17020031.

3. Chen, Z.; Wu, J.; Ye, X.; Jin, J.; Zhang, W. Global burden, trends, and inequalities of *Clostridioides difficile* infections from 1990 to 2021 and projections to 2040: a systematic analysis. Antibiotics (Basel) 2025, 14, doi:10.3390/antibiotics14070652.

4. Liggett, M.R.; Alam, H.B. Management of severe colitis and toxic megacolon. Clin Colon Rectal Surg 2024, 37, 404–410, doi:10.1055/s-0043-1777665.

5. Asensio, A.; Vallejo-Plaza, A.; Parra, L.M.; Orti-Lucas, R.; Salcedo, I.; Ramos, A.; Cantero, M.; Grupo de trabajo, E. Epidemiology of *Clostridioides difficile* infection in hospitalized patients in Spain: an eight-year review (2012-2019). Enferm Infecc Microbiol Clin (Engl Ed) 2022, 40, 125–130, doi:10.1016/j.eimce.2021.04.008.

6. Edwards, A.N.; Karim, S.T.; Pascual, R.A.; Jowhar, L.M.; Anderson, S.E.; McBride, S.M. Chemical and stress resistances of *Clostridium difficile* spores and vegetative cells. Front Microbiol 2016, 7, 1698, doi:10.3389/fmicb.2016.01698.

7. Shen, A. *Clostridioides difficile* spores: bile acid sensors and trojan horses of transmission. Clin Colon Rectal Surg 2020, 33, 58–66, doi:10.1055/s-0040-1701230.

8. Smits, W.K.; Lyras, D.; Lacy, D.B.; Wilcox, M.H.; Kuijper, E.J. *Clostridium difficile* infection. Nat Rev Dis Primers 2016, 2, 16020, doi:10.1038/nrdp.2016.20.

9. Lawler, A.J.; Lambert, P.A.; Worthington, T. A revised understanding of *Clostridioides difficile* spore germination. Trends Microbiol. 2020, 28, 744–752, doi:10.1016/j.tim.2020.03.004.

10. Buddle, J.E.; Fagan, R.P. Pathogenicity and virulence of *Clostridioides difficile*. Virulence 2023, 14, 2150452, doi:10.1080/21505594.2022.2150452.

11. Dingle, K.E.; Elliott, B.; Robinson, E.; Griffiths, D.; Eyre, D.W.; Stoesser, N.; Vaughan, A.; Golubchik, T.; Fawley, W.N.; Wilcox, M.H.;, et al. Evolutionary history of the *Clostridium difficile* pathogenicity locus. Genome Biol Evol 2014, 6, 36–52, doi:10.1093/gbe/evt204.

12. Majumdar, A.; Govind, R. Regulation of *Clostridioides difficile* toxin production. Curr. Opin. Microbiol. 2022, 65, 95–100, doi:10.1016/j.mib.2021.10.018.

13. Kordus, S.L.; Thomas, A.K.; Lacy, D.B. *Clostridioides difficile* toxins: mechanisms of action and antitoxin therapeutics. Nat Rev Microbiol 2022, 20, 285–298, doi:10.1038/s41579-021-00660-2.

14. Wen, X.; Liu, X.; Wan, K.; Liu, H.; Zhang, C.; Zhang, X.; Wen, Q. Mechanisms of *Clostridioides difficile* glucosyltransferase toxins and their roles in pathology: insights and emerging therapeutic strategies. Front Cell Infect Microbiol 2025, 15, 1641564, doi:10.3389/fcimb.2025.1641564.

15. Sorg, J.A.; Sonenshein, A.L. Bile salts and glycine as cogerminants for *Clostridium difficile* spores. J. Bacteriol. 2008, 190, 2505–2512, doi:10.1128/JB.01765-07.

16. Marshall, A.; McGrath, J.W.; Graham, R.; McMullan, G. Food for thought-the link between *Clostridioides difficile* metabolism and pathogenesis. PLoS Pathog 2023, 19, e1011034, doi:10.1371/journal.ppat.1011034.

17. Gregory, A.L.; Pensinger, D.A.; Hryckowian, A.J. A short chain fatty acid-centric view of *Clostridioides difficile* pathogenesis. PLoS Pathog 2021, 17, e1009959, doi:10.1371/journal.ppat.1009959.

18. Bien, J.; Palagani, V.; Bozko, P. The intestinal microbiota dysbiosis and *Clostridium difficile* infection: is there a relationship with inflammatory bowel disease? Ther Adv Gastroenterol 2013, 6, 53–68, doi:10.1177/1756283X12454590.

19. Moore, J.H.; Salahi, A.; Honrado, C.; Warburton, C.; Tate, S.; Warren, C.A.; Swami, N.S. Correlating antibiotic-induced dysbiosis to *Clostridioides difficile* spore germination and host susceptibility to infection using an ex vivo assay. ACS Infect Dis 2023, 9, 1878–1888, doi:10.1021/acsinfecdis.3c00192.

20. Normington, C.; Chilton, C.H.; Buckley, A.M. *Clostridioides difficile* infections; new treatments and future perspectives. Curr Opin Gastroenterol 2024, 40, 7–13, doi:10.1097/MOG.0000000000000989.

21. Abujamel, T.; Cadnum, J.L.; Jury, L.A.; Sunkesula, V.C.; Kundrapu, S.; Jump, R.L.; Stintzi, A.C.; Donskey, C.J. Defining the vulnerable period for re-establishment of *Clostridium difficile* colonization after treatment of *C. difficile* infection with oral vancomycin or metronidazole. PLoS One 2013, 8, e76269, doi:10.1371/journal.pone.0076269.

22. Krutova, M.; Wilcox, M.; Kuijper, E. Clostridioides difficile infection: are the three currently used antibiotic treatment options equal from pharmacological and microbiological points of view? Int. J. Infect. Dis. 2022, 124, 118–123, doi:10.1016/j.ijid.2022.09.013.

23. Mullane, K. Fidaxomicin in *Clostridium difficile* infection: latest evidence and clinical guidance. Ther Adv Chronic Dis 2014, 5, 69–84, doi:10.1177/2040622313511285.

24. Liao, J.X.; Appaneal, H.J.; Vicent, M.L.; Vyas, A.; LaPlante, K.L. Path of least recurrence: a systematic review and meta-analysis of fidaxomicin versus vancomycin for *Clostridioides difficile* infection. Pharmacotherapy 2022, 42, 810–827, doi:10.1002/phar.2734.

25. Bishop, E.J.; Tiruvoipati, R. Management of *Clostridioides difficile* infection in adults and challenges in clinical practice: review and comparison of current IDSA/SHEA, ESCMID and ASID guidelines. J. Antimicrob. Chemother. 2022, 78, 21–30, doi:10.1093/jac/dkac404.

26. van Prehn, J.; Reigadas, E.; Vogelzang, E.H.; Bouza, E.; Hristea, A.; Guery, B.; Krutova, M.; Noren, T.; Allerberger, F.; Coia, J.E.;, et al. European Society of Clinical Microbiology and Infectious Diseases: 2021 update on the treatment guidance document for *Clostridioides difficile* infection in adults. Clin Microbiol Infect 2021, 27 *Suppl 2*, S1–S21, doi:10.1016/j.cmi.2021.09.038.

27. Dureja, C.; Olaitan, A.O.; Hurdle, J.G. Mechanisms and impact of antimicrobial resistance in *Clostridioides difficile*. Curr. Opin. Microbiol. 2022, 66, 63–72, doi:10.1016/j.mib.2022.01.004.

28. Peng, Z.; Jin, D.; Kim, H.B.; Stratton, C.W.; Wu, B.; Tang, Y.W.; Sun, X. Update on antimicrobial resistance in *Clostridium difficile*: resistance mechanisms and antimicrobial susceptibility testing. J. Clin. Microbiol. 2017, 55, 1998–2008, doi:10.1128/JCM.02250-16.

29. Redmond, S.N.; Cadnum, J.L.; Jencson, A.L.; Kaple, C.E.; Wilson, B.M.; Skinner, A.M.; Gargis, A.S.; Hwang, M.; Choi, H.; Chatterjee, P.;, et al. Emergence and spread of *Clostridioides difficile* isolates with reduced fidaxomicin susceptibility in an acute care hospital. Clin. Infect. Dis. 2025, 80, 984–991, doi:10.1093/cid/ciaf028.

30. Tickler, I.A.; Goering, R.V.; Tenover, F.C. History and evolution of the hypervirulent *Clostridioides difficile* ribotype 027 lineage. Microorganisms 2025, 13, doi:10.3390/microorganisms13102376.

31. Robinson, C.D.; Auchtung, J.M.; Collins, J.; Britton, R.A. Epidemic *Clostridium difficile* strains demonstrate increased competitive fitness compared to nonepidemic isolates. Infect. Immun. 2014, 82, 2815–2825, doi:10.1128/IAI.01524-14.

32. Petrovska, B.B. Historical review of medicinal plants’ usage. Pharmacogn Rev 2012, 6, 1–5, doi:10.4103/0973-7847.95849.

33. Julian-Flores, A.; Aguilar-Zarate, P.; Michel, M.R.; Sepulveda-Torre, L.; Torres-Leon, C.; Aguilar, C.N.; Chavez-Gonzalez, M.L. Exploring the therapeutic potential of medicinal plants in the context of gastrointestinal health: a review. Plants (Basel) 2025, 14, doi:10.3390/plants14050642.

34. Plaatjie, M.T.A.; Onyiche, T.E.; Ramatla, T.; Bezuidenhout, J.J.; Legoabe, L.; Nyembe, N.I.; Thekisoe, O. A scoping review on efficacy and safety of medicinal plants used for the treatment of diarrhea in sub-Saharan Africa. Trop Med Health 2024, 52, 6, doi:10.1186/s41182-023-00569-x.

35. Palombo, E.A. Phytochemicals from traditional medicinal plants used in the treatment of diarrhoea: modes of action and effects on intestinal function. Phytother. Res. 2006, 20, 717–724, doi:10.1002/ptr.1907.

36. Adeyemi, O.O.; Alabi, A.S.; Adeyemi, O.A.; Talabi, O.T.; Abidakun, O.M.; Joel, I.Y.; Stonehouse, N.J. Acute gastroenteritis and the usage pattern of antibiotics and traditional herbal medications for its management in a Nigerian community. PLoS One 2021, 16, e0257837, doi:10.1371/journal.pone.0257837.

37. Boeing, T.; da Silva, L.M.; Somensi, L.B.; Cury, B.J.; Michels Costa, A.P.; Petreanu, M.; Niero, R.; de Andrade, S.F. Antiulcer mechanisms of *Vernonia condensata* Baker: A medicinal plant used in the treatment of gastritis and gastric ulcer. J. Ethnopharmacol. 2016, 184, 196–207, doi:10.1016/j.jep.2016.02.049.

38. Ardalani, H.; Hadipanah, A.; Sahebkar, A. Medicinal plants in the treatment of peptic ulcer disease: a review. Mini Rev Med Chem 2020, 20, 662–702, doi:10.2174/1389557520666191227151939.

39. Kim, Y.S.; Kim, J.W.; Ha, N.Y.; Kim, J.; Ryu, H.S. Herbal therapies in functional gastrointestinal disorders: a narrative review and clinical implication. Front Psychiatry 2020, 11, 601, doi:10.3389/fpsyt.2020.00601.

40. Holtmann, G.; Schrenk, D.; Madisch, A.; Allescher, H.D.; Ulrich-Merzenich, G.; Mearin, F.; Larrey, D.; Malfertheiner, P. Use of evidence-based herbal medicines for patients with functional gastrointestinal disorders: a conceptional framework for risk-benefit assessment and regulatory approaches. Dig. Dis. 2020, 38, 269–279, doi:10.1159/000504570.

41. Qassadi, F.I.; Zhu, Z.; Monaghan, T.M. Plant-derived products with therapeutic potential against gastrointestinal bacteria. Pathogens 2023, 12, doi:10.3390/pathogens12020333.

42. Oliveira, M.; Madureira-Carvalho, A.; Dinis-Oliveira, R.J.; Dias da Silva, D. Non-antibiotic therapies for multidrug-resistant gastrointestinal infections: an overview of the use of probiotics, natural compounds, and bacteriophages. Front Antibiot 2025, 4, 1554061, doi:10.3389/frabi.2025.1554061.

43. Roshan, N.; Riley, T.V.; Hammer, K.A. Antimicrobial activity of natural products against *Clostridium difficile in vitro*. J. Appl. Microbiol. 2017, 123, 92–103, doi:10.1111/jam.13486.

44. Roshan, N.; Riley, T.V.; Knight, D.R.; Hammer, K.A. Effect of natural products on the production and activity of *Clostridium difficile* toxins *in vitro*. Sci Rep 2018, 8, 15735, doi:10.1038/s41598-018-33954-2.

45. Wu, Z.; Xu, Q.; Li, A.; Lv, L.; Li, L. Apple polyphenol extract suppresses *Clostridioides difficile* infection in a mouse model. Metabolites 2022, 12, doi:10.3390/metabo12111042.

46. Wu, X.; Alam, M.Z.; Feng, L.; Tsutsumi, L.S.; Sun, D.; Hurdle, J.G. Prospects for flavonoid and related phytochemicals as nature-inspired treatments for *Clostridium difficile* infection. J. Appl. Microbiol. 2014, 116, 23–31, doi:10.1111/jam.12344.

47. Pellissery, A.J.; Vinayamohan, P.G.; Kuttappan, D.A.; Mishra, N.; Fragomeni, B.O.; Maas, K.; Mooyottu, S.; Venkitanarayanan, K. Protective effect of baicalin against *Clostridioides difficile* infection in mice. Antibiotics (Basel) 2021, 10, doi:10.3390/antibiotics10080926.

48. Yang, X.; Zheng, D.; Yong, J.; Li, Y.; Sun, Y.; Zhao, F.; Tang, D.; Xie, Y.; Bi, D. Baicalein and berberine inhibit the growth and virulence of *Clostridioides difficile*. Pathogens 2025, 14, doi:10.3390/pathogens14070662.

49. Wang, W.; Cao, J.; Yang, J.; Niu, X.; Liu, X.; Zhai, Y.; Qiang, C.; Niu, Y.; Li, Z.; Dong, N.;, et al. Antimicrobial activity of tannic acid *in vitro* and its protective effect on mice against *Clostridioides difficile*. Microbiol Spectr 2023, 11, e0261822, doi:10.1128/spectrum.02618-22.

50. González, A.; Casado, J.; Lanas, Á. Fighting the antibiotic crisis: flavonoids as promising antibacterial drugs against *Helicobacter pylori* Infection. Front Cell Infect Microbiol 2021, 11, 709749, doi:10.3389/fcimb.2021.709749.

51. Khameneh, B.; Eskin, N.A.M.; Iranshahy, M.; Fazly Bazzaz, B.S. Phytochemicals: a promising weapon in the arsenal against antibiotic-resistant bacteria. Antibiotics (Basel) 2021, 10, doi:10.3390/antibiotics10091044.

52. Woo, S.; Marquez, L.; Crandall, W.J.; Risener, C.J.; Quave, C.L. Recent advances in the discovery of plant-derived antimicrobial natural products to combat antimicrobial resistant pathogens: insights from 2018-2022. Nat. Prod. Rep. 2023, 40, 1271–1290, doi:10.1039/d2np00090c.

53. Khare, T.; Anand, U.; Dey, A.; Assaraf, Y.G.; Chen, Z.S.; Liu, Z.; Kumar, V. Exploring phytochemicals for combating antibiotic resistance in microbial pathogens. Front Pharmacol 2021, 12, 720726, doi:10.3389/fphar.2021.720726.

54. Sivaranjani, M.; Prakash, M.; Gowrishankar, S.; Rathna, J.; Pandian, S.K.; Ravi, A.V. *In vitro* activity of alpha-mangostin in killing and eradicating *Staphylococcus epidermidis* RP62A biofilms. Appl. Microbiol. Biotechnol. 2017, 101, 3349–3359, doi:10.1007/s00253-017-8231-7.

55. Gu, Y.; Dong, J.; Li, J.; Luo, Q.; Dong, X.; Tang, G.; Zhang, J.; Du, X.; Pu, Q.; He, L.;, et al. Antibacterial activity and mechanism of sanguinarine against *Staphylococcus aureus* by interfering with the permeability of the cell wall and membrane and inducing bacterial ROS production. Front Vet Sci 2023, 10, 1121082, doi:10.3389/fvets.2023.1121082.

56. Chaieb, K.; Kouidhi, B.; Jrah, H.; Mahdouani, K.; Bakhrouf, A. Antibacterial activity of Thymoquinone, an active principle of *Nigella sativa* and its potency to prevent bacterial biofilm formation. BMC Complement Altern Med 2011, 11, 29, doi:10.1186/1472-6882-11-29.

57. Zhu, Z.; Zhao, S.; Wang, C. Antibacterial, antifungal, antiviral, and antiparasitic activities of *Peganum harmala* and its ingredients: a review. Molecules 2022, 27, doi:10.3390/molecules27134161.

58. Du, R.L.; Chow, H.Y.; Chen, Y.W.; Chan, P.H.; Daniel, R.A.; Wong, K.Y. Gossypol acetate: A natural polyphenol derivative with antimicrobial activities against the essential cell division protein FtsZ. Front Microbiol 2022, 13, 1080308, doi:10.3389/fmicb.2022.1080308.

59. Ransom, E.M.; Kaus, G.M.; Tran, P.M.; Ellermeier, C.D.; Weiss, D.S. Multiple factors contribute to bimodal toxin gene expression in *Clostridioides* (*Clostridium*) *difficile*. Mol. Microbiol. 2018, 110, 533–549, doi:10.1111/mmi.14107.

60. Bursulaya, B.D.; Totrov, M.; Abagyan, R.; Brooks, C.L., 3rd. Comparative study of several algorithms for flexible ligand docking. J. Comput. Aided Mol. Des. 2003, 17, 755–763, doi:10.1023/b:jcam.0000017496.76572.6f.

61. Cao, X.; Boyaci, H.; Chen, J.; Bao, Y.; Landick, R.; Campbell, E.A. Basis of narrow-spectrum activity of fidaxomicin on *Clostridioides difficile*. Nature 2022, 604, 541–545, doi:10.1038/s41586-022-04545-z.

62. Kouba, T.; Pospisil, J.; Hnilicova, J.; Sanderova, H.; Barvik, I.; Krasny, L. The core and holoenzyme forms of RNA polymerase from *Mycobacterium smegmatis*. J. Bacteriol. 2019, 201, doi:10.1128/JB.00583-18.

63. Louie, T.J.; Cannon, K.; Byrne, B.; Emery, J.; Ward, L.; Eyben, M.; Krulicki, W. Fidaxomicin preserves the intestinal microbiome during and after treatment of *Clostridium difficile* infection (CDI) and reduces both toxin reexpression and recurrence of CDI. Clin. Infect. Dis. 2012, 55 *Suppl 2*, S132–142, doi:10.1093/cid/cis338.

64. Marchandin, H.; Anjou, C.; Poulen, G.; Freeman, J.; Wilcox, M.; Jean-Pierre, H.; Barbut, F. In vivo emergence of a still uncommon resistance to fidaxomicin in the urgent antimicrobial resistance threat *Clostridioides difficile*. J. Antimicrob. Chemother. 2023, 78, 1992–1999, doi:10.1093/jac/dkad194.

65. Littman, E.; Winningham, N.; Carson, T.B.; Hidalgo, I.M. Black seed oil, bentonite clay, and probiotics: a comprehensive holistic cure for *Clostridium difficile* infection in a 2-year-old female child. Case Rep Infect Dis 2022, 2022, 2002488, doi:10.1155/2022/2002488.

66. Tang, Z.W.; Zhang, C.E.; Ma, F.Z.; Cui, Y.T.; Ye, R.H.; Pu, S.B.; Ma, Z.J. *Scutellaria baicalensis* Georgi alleviates *Clostridium difficile* associated diarrhea and its modulatory effects on the gut microbiota. Fitoterapia 2024, 176, 105973, doi:10.1016/j.fitote.2024.105973.

67. Martínez-Alva, J.E.; Espinoza-Simón, E.; Bayona-Pérez, Y.; Ruiz-Pérez, N.C.; Ochoa, S.A.; Xicohtencatl-Cortés, J.; Torres, J.; Romo-Castillo, M. In vitro analysis of extracts of plant used in Mexican traditional medicine, which are useful to combat *Clostridioides difficile* infection. Pathogens 2022, 11, doi:10.3390/pathogens11070774.

68. Ruiz-Pérez, N.C.; Bayona-Pérez, Y.; Guzmán-Gutiérrez, S.L.; Reyes-Chilpa, R.; Luna-Pineda, V.M.; Torres, J.; Romo-Castillo, M. Metronidazole and vancomycin have a synergic effect, with plant extracts as helpful tools to combat *Clostridioides difficile* infections. Antibiotics (Basel) 2025, 14, doi:10.3390/antibiotics14010054.

69. Mody, D.; Athamneh, A.I.M.; Seleem, M.N. Curcumin: A natural derivative with antibacterial activity against *Clostridium difficile*. J Glob Antimicrob Resist 2020, 21, 154–161, doi:10.1016/j.jgar.2019.10.005.

70. Reshi, Z.A.; Ahmad, W.; Lukatkin, A.S.; Javed, S.B. From nature to lab: a review of secondary metabolite biosynthetic pathways, environmental influences, and *in vitro* approaches. Metabolites 2023, 13, doi:10.3390/metabo13080895.

71. Abass, S.; Parveen, R.; Irfan, M.; Malik, Z.; Husain, S.A.; Ahmad, S. Mechanism of antibacterial phytoconstituents: an updated review. Arch. Microbiol. 2024, 206, 325, doi:10.1007/s00203-024-04035-y.

72. Mugumbate, G.; Overington, J.P. The relationship between target-class and the physicochemical properties of antibacterial drugs. Bioorg. Med. Chem. 2015, 23, 5218–5224, doi:10.1016/j.bmc.2015.04.063.

73. Gao, Y.; Sun, J.; Li, W.; Deng, W.; Wang, Y.; Li, X.; Yang, Z. Sophoraflavanone G: A review of the phytochemistry and pharmacology. Fitoterapia 2024, 177, 106080, doi:10.1016/j.fitote.2024.106080.

74. Gorecka, H.; Guzniczak, M.; Buzalewicz, I.; Ulatowska-Jarza, A.; Korzekwa, K.; Kaczorowska, A. Alpha-mangostin: a review of current research on its potential as a novel antimicrobial and anti-biofilm agent. Int J Mol Sci 2025, 26, doi:10.3390/ijms26115281.

75. Aly, S.H.; Elissawy, A.M.; Eldahshan, O.A.; Elshanawany, M.A.; Efferth, T.; Singab, A.N.B. The pharmacology of the genus *Sophora* (Fabaceae): An updated review. Phytomedicine 2019, 64, 153070, doi:10.1016/j.phymed.2019.153070.

76. Boozari, M.; Soltani, S.; Iranshahi, M. Biologically active prenylated flavonoids from the genus *Sophora* and their structure-activity relationship-A review. Phytother. Res. 2019, 33, 546–560, doi:10.1002/ptr.6265.

77. Cheng, W.; Liu, D.; Guo, M.; Li, H.; Wang, Q. Sophoraflavanone G suppresses the progression of triple-negative breast cancer via the inactivation of EGFR-PI3K-AKT signaling. Drug Dev Res 2022, 83, 1138–1151, doi:10.1002/ddr.21938.

78. Gutierrez, J.; Bakke, A.; Vatta, M.; Merrill, A.R. Plant natural products as antimicrobials for control of *Streptomyces scabies*: a causative agent of the common scab disease. Front Microbiol 2021, 12, 833233, doi:10.3389/fmicb.2021.833233.

79. Weng, Z.; Zeng, F.; Wang, M.; Guo, S.; Tang, Z.; Itagaki, K.; Lin, Y.; Shen, X.; Cao, Y.; Duan, J.A.;, et al. Antimicrobial activities of lavandulylated flavonoids in *Sophora flavences* against methicillin-resistant *Staphylococcus aureus* via membrane disruption. J Adv Res 2024, 57, 197–212, doi:10.1016/j.jare.2023.04.017.

80. Sychrova, A.; Skovranova, G.; Culenova, M.; Bittner Fialova, S. Prenylated flavonoids in topical infections and wound healing. Molecules 2022, 27, doi:10.3390/molecules27144491.

81. Sun, Z.L.; Sun, S.C.; He, J.M.; Lan, J.E.; Gibbons, S.; Mu, Q. Synergism of sophoraflavanone G with norfloxacin against effluxing antibiotic-resistant *Staphylococcus aureus*. Int. J. Antimicrob. Agents 2020, 56, 106098, doi:10.1016/j.ijantimicag.2020.106098.

82. Kim, C.S.; Park, S.N.; Ahn, S.J.; Seo, Y.W.; Lee, Y.J.; Lim, Y.K.; Freire, M.O.; Cho, E.; Kook, J.K. Antimicrobial effect of sophoraflavanone G isolated from *Sophora flavescens* against mutans streptococci. Anaerobe 2013, 19, 17–21, doi:10.1016/j.anaerobe.2012.11.003.

83. Cha, J.D.; Moon, S.E.; Kim, J.Y.; Jung, E.K.; Lee, Y.S. Antibacterial activity of sophoraflavanone G isolated from the roots of *Sophora flavescens* against methicillin-resistant *Staphylococcus aureus*. Phytother. Res. 2009, 23, 1326–1331, doi:10.1002/ptr.2540.

84. Kim, D.; Kim, K. Antibacterial effect of sophoraflavanone G by destroying the cell wall of *Enterococcus faecium*. J Appl Pharm Sci 2020, 10, 59–64, doi:10.7324/JAPS.2020.10907.

85. Li, Y.; Zhang, Y.; Lin, W.; Wan, P.; Pan, J.; Ding, H. Sophoraflavanone G ameliorates *Riemerella anatipestifer* infection *in vivo* and *in vitro*. Poult. Sci. 2025, 104, 106000, doi:10.1016/j.psj.2025.106000.

86. An, J.X.; Jiang, W.Q.; Li, A.P.; Zhang, W.; Zhang, L.J.; Wang, R.; Zhang, Z.J.; Zhang, S.Y.; Liu, Y.Q. Antibacterial activities of prenylated flavonoids from *Sophora flavences* against *Xanthomonas oryzae* pv *oryzae*. J. Agric. Food Chem. 2025, 73, 17576–17589, doi:10.1021/acs.jafc.5c01595.

87. Li, P.; Li, C.; Nie, L.; Semple, S.J.; Chai, W.C.; Venter, H.; Lian, Y.L.; Dong, P.Z.; Xiang, L. HPLC quantification of fourteen flavonoids in *Sophora flavescens* Aiton extracts and component-effect relationship against *Acinetobacter baumannii*. Nat Prod Res 2025, 1–6, doi:10.1080/14786419.2025.2595535.

88. Sohn, H.Y.; Son, K.H.; Kwon, C.S.; Kwon, G.S.; Kang, S.S. Antimicrobial and cytotoxic activity of 18 prenylated flavonoids isolated from medicinal plants: *Morus alba* L., *Morus mongolica* Schneider, *Broussnetia papyrifera* (L.) Vent, *Sophora flavescens* Ait and *Echinosophora koreensis* Nakai. Phytomedicine 2004, 11, 666–672, doi:10.1016/j.phymed.2003.09.005.

89. Fu, Y.W.; Liu, W.D.; Chen, H.Z.; Lin, D.J.; Hou, T.L.; Guo, S.Q.; Zhang, Q.Z. Antiparasitical efficacy of sophoraflavanone G isolated from *Sophora flavescens* against parasitic protozoa *Ichthyophthirius multifiliis*. Vet. Parasitol. 2022, 306, 109731, doi:10.1016/j.vetpar.2022.109731.

90. González, A.; Salillas, S.; Velázquez-Campoy, A.; Espinosa Angarica, V.; Fillat, M.F.; Sancho, J.; Lanas, Á. Identifying potential novel drugs against *Helicobacter pylori* by targeting the essential response regulator HsrA. Sci Rep 2019, 9, 11294, doi:10.1038/s41598-019-47746-9.

91. Tsuchiya, H.; Iinuma, M. Reduction of membrane fluidity by antibacterial sophoraflavanone G isolated from *Sophora exigua*. Phytomedicine 2000, 7, 161–165, doi:10.1016/S0944-7113(00)80089-6.

92. Li, W.; Gao, J.; Wang, M.; Xie, Z.; Guo, Z.; Chen, Z.; Jia, J.; Long, G.; Wang, A. Discovery of antibacterial active components from the root barks of *Sophora flavescens* and evaluation of their antibacterial *in vitro* and infected wound healing activity *in vivo*. J. Ethnopharmacol. 2026, 366, 121617, doi:10.1016/j.jep.2026.121617.

93. Chan, B.C.; Yu, H.; Wong, C.W.; Lui, S.L.; Jolivalt, C.; Ganem-Elbaz, C.; Paris, J.M.; Morleo, B.; Litaudon, M.; Lau, C.B.;, et al. Quick identification of kuraridin, a noncytotoxic anti-MRSA (methicillin-resistant *Staphylococcus aureus*) agent from *Sophora flavescens* using high-speed counter-current chromatography. J Chromatogr B Analyt Technol Biomed Life Sci 2012, 880, 157–162, doi:10.1016/j.jchromb.2011.11.039.

94. Pedraza-Chaverri, J.; Cardenas-Rodriguez, N.; Orozco-Ibarra, M.; Perez-Rojas, J.M. Medicinal properties of mangosteen (*Garcinia mangostana*). Food Chem. Toxicol. 2008, 46, 3227–3239, doi:10.1016/j.fct.2008.07.024.

95. Ovalle-Magallanes, B.; Eugenio-Perez, D.; Pedraza-Chaverri, J. Medicinal properties of mangosteen (*Garcinia mangostana* L.): A comprehensive update. Food Chem. Toxicol. 2017, 109, 102–122, doi:10.1016/j.fct.2017.08.021.

96. Anis, Y.; Labana, R.V.; Mendonca, D.; Ayunee, S.; Dimasin, R.V.D.; Bodade, R.; Sukati, S.; Boonhok, R.; Oliveira, S.M.R.; Girol, A.P.;, et al. Therapeutic insights into *Garcinia mangostana*: bioactivities, challenges, and future directions in drug discovery. Trop Biomed 2025, 42, 169–183, doi:10.47665/tb.42.2.010.

97. Chin, Y.W.; Kinghorn, A.D. Structural characterization, biological effects, and synthetic studies on xanthones from mangosteen (*Garcinia mangostana*), a popular botanical dietary supplement. Mini Rev Org Chem 2008, 5, 355–364, doi:10.2174/157019308786242223.

98. Gutierrez-Orozco, F.; Failla, M.L. Biological activities and bioavailability of mangosteen xanthones: a critical review of the current evidence. Nutrients 2013, 5, 3163–3183, doi:10.3390/nu5083163.

99. Do, H.T.T.; Cho, J. Mangosteen pericarp and its bioactive xanthones: potential therapeutic value in Alzheimer’s disease, Parkinson’s disease, and depression with pharmacokinetic and safety profiles. Int J Mol Sci 2020, 21, doi:10.3390/ijms21176211.

100. Thew, H.Y.; Tan, Y.C.; Ong, Y.S.; Goh, B.H.; Khaw, K.Y. A systematic review of neuroprotective effects of mangosteen and its xanthones against oxidative stress and inflammation. Planta Med. 2025, 91, 786–801, doi:10.1055/a-2665-2226.

101. Eiselt, V.A.; Bereswill, S.; Heimesaat, M.M. Recent evidence on prominent anti-bacterial capacities of compounds derived from the mangosteen fruit. Eur J Microbiol Immunol (Bp) 2025, 15, 63–73, doi:10.1556/1886.2025.00006.

102. Al-Massarani, S.M.; El Gamal, A.A.; Al-Musayeib, N.M.; Mothana, R.A.; Basudan, O.A.; Al-Rehaily, A.J.; Farag, M.; Assaf, M.H.; El Tahir, K.H.; Maes, L. Phytochemical, antimicrobial and antiprotozoal evaluation of *Garcinia mangostana* pericarp and alpha-mangostin, its major xanthone derivative. Molecules 2013, 18, 10599–10608, doi:10.3390/molecules180910599.

103. Yuvanatemiya, V.; Srean, P.; Klangbud, W.K.; Venkatachalam, K.; Wongsa, J.; Parametthanuwat, T.; Charoenphun, N. A review of the influence of various extraction techniques and the biological effects of the xanthones from mangosteen (*Garcinia mangostana* L.) pericarps. Molecules 2022, 27, doi:10.3390/molecules27248775.

104. Koh, J.J.; Qiu, S.; Zou, H.; Lakshminarayanan, R.; Li, J.; Zhou, X.; Tang, C.; Saraswathi, P.; Verma, C.; Tan, D.T.;, et al. Rapid bactericidal action of alpha-mangostin against MRSA as an outcome of membrane targeting. Biochim. Biophys. Acta 2013, 1828, 834–844, doi:10.1016/j.bbamem.2012.09.004.

105. Phitaktim, S.; Chomnawang, M.; Sirichaiwetchakoon, K.; Dunkhunthod, B.; Hobbs, G.; Eumkeb, G. Synergism and the mechanism of action of the combination of alpha-mangostin isolated from *Garcinia mangostana* L. and oxacillin against an oxacillin-resistant Staphylococcus saprophyticus. BMC Microbiol 2016, 16, 195, doi:10.1186/s12866-016-0814-4.

106. Felix, L.; Mishra, B.; Khader, R.; Ganesan, N.; Mylonakis, E. *In vitro* and *in vivo* bactericidal and antibiofilm efficacy of alpha mangostin against *Staphylococcus aureus* persister cells. Front Cell Infect Microbiol 2022, 12, 898794, doi:10.3389/fcimb.2022.898794.

107. Ye, H.; Wang, Q.; Zhu, F.; Feng, G.; Yan, C.; Zhang, J. Antifungal activity of alpha-mangostin against *Colletotrichum gloeosporioides in vitro* and *in vivo*. Molecules 2020, 25, doi:10.3390/molecules25225335.

108. Sangkanu, S.; Mitsuwan, W.; Mahabusarakam, W.; Jimoh, T.O.; Wilairatana, P.; Girol, A.P.; Verma, A.K.; de Lourdes Pereira, M.; Rahmatullah, M.; Wiart, C.;, et al. Anti-*Acanthamoeba* synergistic effect of chlorhexidine and *Garcinia mangostana* extract or alpha-mangostin against *Acanthamoeba triangularis* trophozoite and cyst forms. Sci Rep 2021, 11, 8053, doi:10.1038/s41598-021-87381-x.

109. Suroengrit, A.; Cao, V.; Wilasluck, P.; Deetanya, P.; Wangkanont, K.; Hengphasatporn, K.; Harada, R.; Chamni, S.; Leelahavanichkul, A.; Shigeta, Y.;, et al. Alpha and gamma mangostins inhibit wild-type B SARS-CoV-2 more effectively than the SARS-CoV-2 variants and the major target is unlikely the 3C-like protease. Heliyon 2024, 10, e31987, doi:10.1016/j.heliyon.2024.e31987.

110. Tarasuk, M.; Songprakhon, P.; Chieochansin, T.; Choomee, K.; Na-Bangchang, K.; Yenchitsomanus, P.T. Alpha-mangostin inhibits viral replication and suppresses nuclear factor kappa B (NF-kappaB)-mediated inflammation in dengue virus infection. Sci Rep 2022, 12, 16088, doi:10.1038/s41598-022-20284-7.

111. Patil, P.; Agrawal, M.; Almelkar, S.; Jeengar, M.K.; More, A.; Alagarasu, K.; Kumar, N.V.; Mainkar, P.S.; Parashar, D.; Cherian, S. *In vitro* and *in vivo* studies reveal alpha-Mangostin, a xanthonoid from *Garcinia mangostana*, as a promising natural antiviral compound against chikungunya virus. Virol J 2021, 18, 47, doi:10.1186/s12985-021-01517-z.

112. Sivaranjani, M.; Leskinen, K.; Aravindraja, C.; Saavalainen, P.; Pandian, S.K.; Skurnik, M.; Ravi, A.V. Deciphering the antibacterial mode of action of alpha-mangostin on *Staphylococcus epidermidis* RP62A through an integrated transcriptomic and proteomic approach. Front Microbiol 2019, 10, 150, doi:10.3389/fmicb.2019.00150.

113. Liu, D.; Li, Z.; Cheng, J.; Xiao, W.; Zheng, Y.; Liu, G.; Zeng, J.; Li, S.; Wang, Z.; Wang, Y.; et al. alpha-Mangostin attenuates *Pseudomonas aeruginosa* virulence by targeting PqsR and inhibiting PQS-mediated quorum sensing. Virulence 2026, 17, 2679324, doi:10.1080/21505594.2026.2679324.

114. Sivaranjani, M.; Srinivasan, R.; Aravindraja, C.; Karutha Pandian, S.; Veera Ravi, A. Inhibitory effect of alpha-mangostin on *Acinetobacter baumannii* biofilms -an *in vitro* study. Biofouling 2018, 34, 579–593, doi:10.1080/08927014.2018.1473387.

115. Nguyen, P.T.; Falsetta, M.L.; Hwang, G.; Gonzalez-Begne, M.; Koo, H. alpha-Mangostin disrupts the development of *Streptococcus mutans* biofilms and facilitates its mechanical removal. PLoS One 2014, 9, e111312, doi:10.1371/journal.pone.0111312.

116. Stolz, B.J.; Abouelkhair, A.; Abutaleb, N.S.; Seleem, M.N. Evaluation of the antibacterial activity of the natural product alpha-mangostin against *Clostridioides difficile*. PLoS One 2026, 21, e0341857, doi:10.1371/journal.pone.0341857.

117. Stolz, B.J.; Abouelkhair, A.A.; Seleem, M.N. Screening novel antiviral compounds to treat *Clostridioides difficile* infections. PLoS One 2024, 19, e0309624, doi:10.1371/journal.pone.0309624.

118. Suhandi, C.; Wilar, G.; Narsa, A.C.; Mohammed, A.F.A.; El-Rayyes, A.; Muchtaridi, M.; Shamsuddin, S.; Safuan, S.; Wathoni, N. Updating the pharmacological effects of alpha-mangostin compound and unraveling its mechanism of action: a computational study review. Drug Des Devel Ther 2024, 18, 4723–4748, doi:10.2147/DDDT.S478388.

119. Setyawati, L.U.; Nurhidayah, W.; Khairul Ikram, N.K.; Mohd Fuad, W.E.; Muchtaridi, M. General toxicity studies of alpha mangostin from *Garcinia mangostana*: a systematic review. Heliyon 2023, 9, e16045, doi:10.1016/j.heliyon.2023.e16045.

120. Gutierrez-Orozco, F.; Thomas-Ahner, J.M.; Berman-Booty, L.D.; Galley, J.D.; Chitchumroonchokchai, C.; Mace, T.; Suksamrarn, S.; Bailey, M.T.; Clinton, S.K.; Lesinski, G.B.;, et al. Dietary alpha-mangostin, a xanthone from mangosteen fruit, exacerbates experimental colitis and promotes dysbiosis in mice. Mol Nutr Food Res 2014, 58, 1226–1238, doi:10.1002/mnfr.201300771.

121. Croaker, A.; King, G.J.; Pyne, J.H.; Anoopkumar-Dukie, S.; Liu, L. *Sanguinaria canadensis*: traditional medicine, phytochemical composition, biological activities and current uses. Int J Mol Sci 2016, 17, doi:10.3390/ijms17091414.

122. Lu, Q.; Ma, R.; Yang, Y.; Mo, Z.; Pu, X.; Li, C. *Zanthoxylum nitidum* (Roxb.) DC: Traditional uses, phytochemistry, pharmacological activities and toxicology. J. Ethnopharmacol. 2020, 260, 112946, doi:10.1016/j.jep.2020.112946.

123. Lin, L.; Liu, Y.C.; Huang, J.L.; Liu, X.B.; Qing, Z.X.; Zeng, J.G.; Liu, Z.Y. Medicinal plants of the genus *Macleaya* (*Macleaya cordata*, *Macleaya microcarpa*): A review of their phytochemistry, pharmacology, and toxicology. Phytother. Res. 2018, 32, 19–48, doi:10.1002/ptr.5952.

124. Zhang, X.Z.; Chen, M.X.; Hou, R.; Wang, W.Q.; He, Z.D.; You, J.S.; Song, X. Natural alkaloids as antimicrobial agents: mechanisms, potentials and challenges. Molecules 2026, 31, doi:10.3390/molecules31071204.

125. Shi, Z.; Wang, L.; Wang, Z.; Ma, Y.; Li, E.; Xu, P.; Fan, T.; Hou, G. Mitophagy and mitochondrial function regulation by traditional Chinese medicine small molecules in cancer therapy: mechanisms, challenges, and translational opportunities. Phytother. Res. 2026, 40, 1290–1317, doi:10.1002/ptr.70210.

126. Chen, Y.; Yu, D.; Zhu, D.; Muthusamy, S.; Deshpande, M.; Kiruthiga, N.; Theivendren, P.; Rajalakshmi, K.; Wu, S.; Zhu, C. Exploring alkaloids and flavonoids from natural sources: Emerging natural agents for inhibiting cervical cancer progression through apoptosis induction, anti-inflammatory effects, and oxidative stress reduction. Pathol. Res. Pract. 2025, 272, 156092, doi:10.1016/j.prp.2025.156092.

127. Duda-Madej, A.; Viscardi, S.; Stecko, J.; Szymanska, N.; Topola, E.; Pacyga, K.; Szandruk-Bender, M. Can nature overcome invasive gastrointestinal infections? Int J Mol Sci 2025, 26, doi:10.3390/ijms26125795.

128. Imtiaz, I.; Schloss, J.; Bugarcic, A. Interplay between traditional and scientific knowledge: phytoconstituents and their roles in lung and colorectal cancer signaling pathways. Biomolecules 2025, 15, doi:10.3390/biom15030380.

129. Duda-Madej, A.; Viscardi, S.; Szewczyk, W.; Topola, E. Natural alkaloids in cancer therapy: berberine, sanguinarine and chelerythrine against colorectal and gastric cancer. Int J Mol Sci 2024, 25, doi:10.3390/ijms25158375.

130. Huang, L.J.; Lan, J.X.; Wang, J.H.; Huang, H.; Lu, K.; Zhou, Z.N.; Xin, S.Y.; Zhang, Z.Y.; Wang, J.Y.; Dai, P.;, et al. Bioactivity and mechanism of action of sanguinarine and its derivatives in the past 10 years. Biomed. Pharmacother. 2024, 173, 116406, doi:10.1016/j.biopha.2024.116406.

131. Ullah, A.; Ullah, N.; Nawaz, T.; Aziz, T. Molecular mechanisms of sanguinarine in cancer prevention and treatment. Anticancer Agents Med Chem 2023, 23, 765–778, doi:10.2174/1871520622666220831124321.

132. Dvorak, Z.; Simanek, V. Metabolism of sanguinarine: the facts and the myths. Curr Drug Metab 2007, 8, 173–176, doi:10.2174/138920007779815959.

133. Yin, X.; Cao, Y.; Fang, C.; Zhang, C.; Yang, J.; Yu, M.; Cheng, G.; Yang, L. Dihydrosanguinarine: a review of Its pharmacology, structure-activity relationship, toxicity, pharmacokinetics, and clinical prospects. Int J Mol Sci 2026, 27, doi:10.3390/ijms27114852.

134. Wang, X.; Howell, C.P.; Chen, F.; Yin, J.; Jiang, Y. Gossypol--a polyphenolic compound from cotton plant. Adv. Food Nutr. Res. 2009, 58, 215–263, doi:10.1016/S1043-4526(09)58006-0.

135. Gadelha, I.C.; Fonseca, N.B.; Oloris, S.C.; Melo, M.M.; Soto-Blanco, B. Gossypol toxicity from cottonseed products. ScientificWorldJournal 2014, 2014, 231635, doi:10.1155/2014/231635.

136. Kovacic, P. Mechanism of drug and toxic actions of gossypol: focus on reactive oxygen species and electron transfer. Curr. Med. Chem. 2003, 10, 2711–2718, doi:10.2174/0929867033456369.

137. He, X.; Wu, C.; Cui, Y.; Zhu, H.; Gao, Z.; Li, B.; Hua, J.; Zhao, B. The aldehyde group of gossypol induces mitochondrial apoptosis via ROS-SIRT1-p53-PUMA pathway in male germline stem cell. Oncotarget 2017, 8, 100128–100140, doi:10.18632/oncotarget.22044.

138. Coutinho, E.M. Gossypol: a contraceptive for men. Contraception 2002, 65, 259–263, doi:10.1016/s0010-7824(02)00294-9.

139. Keshmiri-Neghab, H.; Goliaei, B. Therapeutic potential of gossypol: an overview. Pharm Biol 2014, 52, 124–128, doi:10.3109/13880209.2013.832776.

140. Paunovic, D.; Rajkovic, J.; Novakovic, R.; Grujic-Milanovic, J.; Mekky, R.H.; Popa, D.; Calina, D.; Sharifi-Rad, J. The potential roles of gossypol as anticancer agent: advances and future directions. Chin Med 2023, 18, 163, doi:10.1186/s13020-023-00869-8.

141. Swarn, S.; Alaseem, A.M.; Sharma, S.; Paria, A.; Prajapati, B.G.; Alasiri, G.; Gandhi, S.M.; Kapoor, D.U. Gossypol-based nanocarriers for cancer treatment: advances and future perspectives. J. Biomater. Sci. Polym. Ed. 2026, 37, 1384–1415, doi:10.1080/09205063.2025.2554978.

142. Sharma, K.; Kumar, M.; Dukare, A.; Vigneshwaran, N.; Thappa, C.; Saxena, S.; Pandiyan, K.; D’Souza, C.; Singh, R. Gossypol and semisynthetic derivatives: chemistry, bioactivities, and mechanism of actions. Chem Biodivers 2025, 22, e202402872, doi:10.1002/cbdv.202402872.

143. Banerjee, A.; Biswas, M.; Shukla, P.; Pathak, R.K. Emerging roles of gossypol in therapy: innovations in prodrug design and nanoformulation frontiers. ChemMedChem 2024, 19, e202400309, doi:10.1002/cmdc.202400309.

144. Lu, Y.; Li, J.; Dong, C.E.; Huang, J.; Zhou, H.B.; Wang, W. Recent advances in gossypol derivatives and analogs: a chemistry and biology view. Future Med Chem 2017, 9, 1243–1275, doi:10.4155/fmc-2017-0046.

145. Zhu, H.; Huang, C.; Di, J.; Chang, Z.; Li, K.; Zhang, S.; Li, X.; Wu, D. Doxorubicin-Fe(III)-gossypol infinite coordination Polymer@PDA:CuO_2_ composite nanoparticles for cost-effective programmed photothermal-chemodynamic-coordinated dual drug chemotherapy trimodal synergistic tumor therapy. ACS Nano 2023, 17, 12544–12562, doi:10.1021/acsnano.3c02401.

146. Hu, Z.; Guan, Y.; Hu, W.; Xu, Z.; Ishfaq, M. An overview of pharmacological activities of baicalin and its aglycone baicalein: New insights into molecular mechanisms and signaling pathways. Iran J Basic Med Sci 2022, 25, 14–26, doi:10.22038/IJBMS.2022.60380.13381.

147. Fan, K.Q.; Zhang, L.; Song, F.; Zhang, Y.H.; Chen, T.; Cheng, X.; Su, N.; Zou, Y.; Yu, T.; Tan, F.;, et al. Pharmacological properties and therapeutic potential of berberine: a comprehensive review. Front Pharmacol 2025, 16, 1604071, doi:10.3389/fphar.2025.1604071.

148. El-Saadony, M.T.; Saad, A.M.; Mohammed, D.M.; Alkafaas, S.S.; Ghosh, S.; Negm, S.H.; Salem, H.M.; Fahmy, M.A.; Mosa, W.F.A.; Ibrahim, E.H.;, et al. Curcumin, an active component of turmeric: biological activities, nutritional aspects, immunological, bioavailability, and human health benefits -a comprehensive review. Front Immunol 2025, 16, 1603018, doi:10.3389/fimmu.2025.1603018.

149. Kirsch, S.H.; Haeckl, F.P.J.; Muller, R. Beyond the approved: target sites and inhibitors of bacterial RNA polymerase from bacteria and fungi. Nat. Prod. Rep. 2022, 39, 1226–1263, doi:10.1039/d1np00067e.

150. Ye, J.; Kan, C.H.; Yang, X.; Ma, C. Inhibition of bacterial RNA polymerase function and protein-protein interactions: a promising approach for next-generation antibacterial therapeutics. RSC Med Chem 2024, 15, 1471–1487, doi:10.1039/d3md00690e.

151. Ma, C.; Yang, X.; Lewis, P.J. Bacterial transcription as a target for antibacterial drug development. Microbiol. Mol. Biol. Rev. 2016, 80, 139–160, doi:10.1128/MMBR.00055-15.

152. Chakraborty, A.K.; Saha, S.; Poria, K.; Samanta, T.; Gautam, S.; Mukhopadhyay, J. A saponin-polybromophenol antibiotic (CU1) from *Cassia fistula* bark against multi-drug resistant bacteria targeting RNA polymerase. Curr Res Pharmacol Drug Discov 2022, 3, 100090, doi:10.1016/j.crphar.2022.100090.

153. Sureshan, M.; Brintha, S.; Jothi, A. Identification of Mulberrofuran as a potent inhibitor of hepatitis A virus 3C^pro^ and RdRP enzymes through structure-based virtual screening, dynamics simulation, and DFT studies. Mol. Divers. 2024, 28, 1609–1628, doi:10.1007/s11030-023-10679-7.

154. Ahmed, E.Z.; Abd El-Sattar, A.M.; Mohamed, E.T.; Abdelmaksoud, M.G.; El-Sayed, H. Green synthesis of nanoselenium by *Ferula assa-foetida* (L.) root extract: Docking study, antimicrobial activity, and its role as a biostimulant in *Vicia faba* (L.) seedlings. BMC Plant Biol 2025, 25, 932, doi:10.1186/s12870-025-06954-4.

155. Srisuwan, S.; Mackin, K.E.; Hocking, D.; Lyras, D.; Bennett-Wood, V.; Voravuthikunchai, S.P.; Robins-Browne, R.M. Antibacterial activity of rhodomyrtone on *Clostridium difficile* vegetative cells and spores *in vitro*. Int. J. Antimicrob. Agents 2018, 52, 724–729, doi:10.1016/j.ijantimicag.2018.08.014.

156. Jackson, S.; Calos, M.; Myers, A.; Self, W.T. Analysis of proline reduction in the nosocomial pathogen *Clostridium difficile*. J. Bacteriol. 2006, 188, 8487–8495, doi:10.1128/JB.01370-06.

157. Tyrrell, K.L.; Citron, D.M.; Leoncio, E.S.; Merriam, C.V.; Goldstein, E.J. Evaluation of cycloserine-cefoxitin fructose agar (CCFA), CCFA with horse blood and taurocholate, and cycloserine-cefoxitin mannitol broth with taurocholate and lysozyme for recovery of *Clostridium difficile* isolates from fecal samples. J. Clin. Microbiol. 2013, 51, 3094–3096, doi:10.1128/JCM.00879-13.

158. Casado, J.; Olivan-Muro, I.; Algarate, S.; Chueca, E.; Salillas, S.; Velazquez-Campoy, A.; Piazuelo, E.; Fillat, M.F.; Sancho, J.; Lanas, A.;, et al. Novel drug-like HsrA inhibitors exhibit potent narrow-spectrum antimicrobial activities against *Helicobacter pylori*. Int J Mol Sci 2024, 25, doi:10.3390/ijms251810175.

159. Babakhani, F.; Bouillaut, L.; Sears, P.; Sims, C.; Gomez, A.; Sonenshein, A.L. Fidaxomicin inhibits toxin production in *Clostridium difficile*. J. Antimicrob. Chemother. 2013, 68, 515–522, doi:10.1093/jac/dks450.

160. Hanwell, M.D.; Curtis, D.E.; Lonie, D.C.; Vandermeersch, T.; Zurek, E.; Hutchison, G.R. Avogadro: an advanced semantic chemical editor, visualization, and analysis platform. J Cheminform 2012, 4, 17, doi:10.1186/1758-2946-4-17.

161. Halgren, T.A. Merck molecular force field. I. Basis, form, scope, parameterization, and performance of MMFF94. J. Comput. Chem. 1996, 17, 490–519.

162. Tirado-Rives, J.; Jorgensen, W.L. Performance of B3LYP density functional methods for a large set of organic molecules. J Chem Theory Comput 2008, 4, 297–306, doi:10.1021/ct700248k.

163. Neese, F.; Wennmohs, F.; Becker, U.; Riplinger, C. The ORCA quantum chemistry program package. J. Chem. Phys. 2020, 152, 224108, doi:10.1063/5.0004608.

164. Morris, G.M.; Huey, R.; Lindstrom, W.; Sanner, M.F.; Belew, R.K.; Goodsell, D.S.; Olson, A.J. AutoDock4 and AutoDockTools4: Automated docking with selective receptor flexibility. J Comput Chem 2009, 30, 2785–2791, doi:10.1002/jcc.21256.

165. Eberhardt, J.; Santos-Martins, D.; Tillack, A.F.; Forli, S. AutoDock Vina 1.2.0: new docking methods, expanded force field, and Python bindings. J Chem Inf Model 2021, 61, 3891–3898, doi:10.1021/acs.jcim.1c00203.

166. Meng, E.C.; Goddard, T.D.; Pettersen, E.F.; Couch, G.S.; Pearson, Z.J.; Morris, J.H.; Ferrin, T.E. UCSF ChimeraX: tools for structure building and analysis. Protein Sci. 2023, 32, e4792, doi:10.1002/pro.4792.

167. Huang, J.; Rauscher, S.; Nawrocki, G.; Ran, T.; Feig, M.; de Groot, B.L.; Grubmuller, H.; MacKerell, A.D., Jr. CHARMM36m: an improved force field for folded and intrinsically disordered proteins. Nat Methods 2017, 14, 71–73, doi:10.1038/nmeth.4067.

168. Acun, B.; Hardy, D.J.; Kale, L.V.; Li, K.; Phillips, J.C.; Stone, J.E. Scalable molecular dynamics with NAMD on the summit system. IBM J Res Dev 2018, 62, 1–9, doi:10.1147/jrd.2018.2888986.

169. Velázquez-Libera, J.L.; Durán-Verdugo, F.; Valdés-Jiménez, A.; Nuñez-Vivanco, G.; Caballero, J. LigRMSD: a web server for automatic structure matching and RMSD calculations among identical and similar compounds in protein-ligand docking. Bioinformatics 2020, 36, 2912–2914, doi:10.1093/bioinformatics/btaa018.

